# Pathogenic CAG repeat expansion in ataxin-2 disrupts region-specific gene expression and RNA splicing

**DOI:** 10.64898/2026.12.17.774953

**Authors:** Ashley B. Robbins, Guillem Chillón, Sayalee Patankar, Beverly L. Davidson

## Abstract

The cerebellum is regionally specialized, with distinct molecular programs across regions. Spinocerebellar ataxia type 2 (SCA2) is caused by a CAG repeat expansion in ATXN2, encoding the RNA-binding protein ataxin-2. Despite its broad expression, SCA2 preferentially affects Purkinje cells, the sole output of the cerebellar cortex, with the greatest loss in the anterior vermis and relative sparing of the posterior. Using region-specific RNA sequencing of SCA2 and wild-type mice, we identify alternative splicing as a layer of cerebellar regional identity, distinct from gene expression. In SCA2 mice, these regional signatures are diminished or reorganized before cell loss, and regionally distinct Purkinje cell identity programs converge. Disease-associated changes in exon usage are concentrated in the vulnerable anterior vermis, in genes controlling membrane excitability and synaptic plasticity. Thus, mutant ataxin-2 erodes cerebellar regional specialization, implicating alternative splicing in regional vulnerability and RNA processing as a therapeutic avenue in SCA2.

## INTRODUCTION

The spinocerebellar ataxias caused by polyglutamine expansion (SCA1, 2, 3, 6, 7, and 17) share a fundamental paradox. Despite ubiquitous expression of the mutant protein across the brain, discrete neuronal populations degenerate while neighboring cell types are relatively spared until late disease^1–4^. In most cases, expression of the mutant allele alone cannot explain this selectivity. Purkinje cells, the sole output neurons of the cerebellar cortex^5^, bear the primary pathological burden, yet their vulnerability is not uniform and differs across Purkinje cell subtypes and cerebellar regions^6,7^. Defining the molecular programs that distinguish vulnerable from resilient cells is central to understanding disease progression and guiding therapeutic approaches.

While local cerebellar circuitry is largely uniform, regional specialization is pronounced, reflecting functional diversity across motor and cognitive domains^8^. The anterior and posterior lobes of the vermis are compositionally and functionally distinct, differing in neuronal subtypes, afferent and efferent connectivity, and functional outputs^8,9^. Aldolase C (Aldoc, Zebrin II) expression partitions Purkinje cells into parasagittal stripes that differ in gene expression, electrophysiological properties, and circuit connectivity^9–12^. Aldoc-negative Purkinje cells predominate in the anterior lobe and fire at higher tonic rates with increased metabolic demand, whereas Aldoc-positive Purkinje cells are enriched in the posterior lobe and fire at lower rates. Intrinsic functional differences have been hypothesized to underlie patterned Purkinje cell vulnerability identified across genetic, environmental, and age-related causes of cerebellar degeneration^13–21^. However, Zebrin II identity alone does not fully explain the spatial patterns of degeneration observed across cerebellar disorders^22,23^.

Transcriptomic studies suggest that disrupted regional identity may be a common feature of polyglutamine ataxias. Single-nucleus RNA sequencing in SCA7 mouse models and human tissues identified Purkinje cell zonal dysregulation as a predominant transcriptional signal at symptom onset, with significant loss of Zebrin II parasagittal striping confirmed histologically in SCA1, SCA2, SCA3, and SCA7 mouse models^23^. Bulk RNA sequencing in a mouse model of SCA1 further revealed a broader disruption of regional heterogeneity across the cerebellum^24^. Notably, spatial vulnerability differs across polyglutamine ataxias. SCA2 and SCA6 preferentially affect the anterior lobe, whereas SCA1 and SCA7 exhibit greater posterior atrophy^25–27^, suggesting that disease-specific mechanisms interact with the intrinsic architecture of the cerebellum to shape regional outcomes. Region-specific transcriptomic profiling has so far focused on SCA1, in which the posterior lobules are more affected^24^.

SCA2 results from CAG repeat expansion in the ATXN2 gene and is the second most common spinocerebellar ataxia, accounting for approximately 15% of cases worldwide^28,29^. Patients present at an average age of 35 with progressive gait ataxia, dysarthria, and oculomotor dysfunction^30^. Volumetric MRI in patients shows selective atrophy of the anterior lobe with relative sparing of the posterior vermis, particularly the flocculonodular lobe^31,32^.

Ataxin-2 is an RNA-binding protein with established roles in mRNA metabolism, regulation of protein translation, and stress granule dynamics^33–37^. It binds AU-rich elements in target mRNA 3’UTRs to promote transcript stability^33^ and interacts with the poly(A)-binding protein PABPC1 and polyribosomes to sustain translation^34,37^. Under cellular stress, ataxin-2 localizes to cytoplasmic stress granules, where it participates in mRNA triage alongside TDP-43 and other RNA-binding proteins^35,36^. Pathological CAG expansion impairs poly(A) RNA binding^33^, disrupts stress granule dynamics^35,36^, and remodels the ataxin-2 interactome^38^, compounding toxic gain-of-function with loss of normal RNA processing. Through these interactions, mutant ataxin-2 is positioned to alter RNA regulation broadly.

Alternative splicing is a further layer of gene regulation directly relevant to SCA2. Splicing programs are highly specific to brain region and neuronal cell type, and differences in exon usage shape the synaptic and electrophysiological properties that distinguish neuronal populations^39,40^. Ataxin-2 binds the neuronal splicing factor RBFOX1, originally identified as ataxin-2 binding protein 1, which controls splicing of synaptic and excitability genes^41,42^. Across SCA1, SCA3, and SCA7 models, presymptomatic splicing changes are repeat length-dependent and shared across disease models, indicating that splicing dysregulation is an early event in pathogenesis^43,44^. Here, we address whether region-specific splicing contributes to cerebellar regional identity, and whether it is disrupted in SCA2.

We performed region-specific bulk RNA sequencing and alternative splicing analysis of anterior (lobules I-III) and posterior (lobules IX-X) cerebellar vermis in BAC-72Q mice, an established model of SCA2^38^, and wild-type littermates at 12 weeks of age, in the absence of overt Purkinje cell loss. We demonstrate that the anterior and posterior vermis are transcriptionally distinct in wild-type animals, reflecting region-specific gene programs across multiple cell types. In BAC-72Q mice, this regional organization is measurably eroded. The distinction between Aldoc-positive and Aldoc-negative Purkinje cell signatures narrows, mainly through loss of Aldoc-positive genes in the posterior vermis, and core Purkinje cell genes decrease throughout the vermis. Alternative splicing, which is patterned in the wild-type cerebellum, is reorganized in disease, with changes in exon usage concentrated in the anterior vermis in genes governing membrane excitability and synaptic plasticity. These findings support loss of regionally restricted signatures and implicate aberrant RNA processing in the regional vulnerability of SCA2.

## RESULTS

### The cerebellar vermis shows regional specialization that is attenuated in BAC-72Q mice

The BAC-72Q mouse model expresses full-length human *ATXN2* with 72 CAG repeats under the control of its endogenous promoter and recapitulates key features of human SCA2, including progressive motor deficits and Purkinje cell pathology^38^. Motor impairment in BAC-72Q mice emerges between 12 and 16 weeks of age. We profiled mice at 12 weeks, at the onset of motor impairment and before late-stage neurodegeneration. To define the spatial transcriptional heterogeneity of the cerebellar vermis and its disruption in SCA2, we performed deep bulk RNA-sequencing (mean 99 ± 19 million reads per sample) on lobules I-III of the anterior lobe and lobules IX-X (nodulus and uvula) of the vermis from BAC-72Q mice and wild-type (WT) littermates (Figure 1A; n = 4 per genotype, 2 female and 2 male, both regions from each mouse, 16 samples). We refer to these as the anterior and posterior vermis.

**Figure 1.**
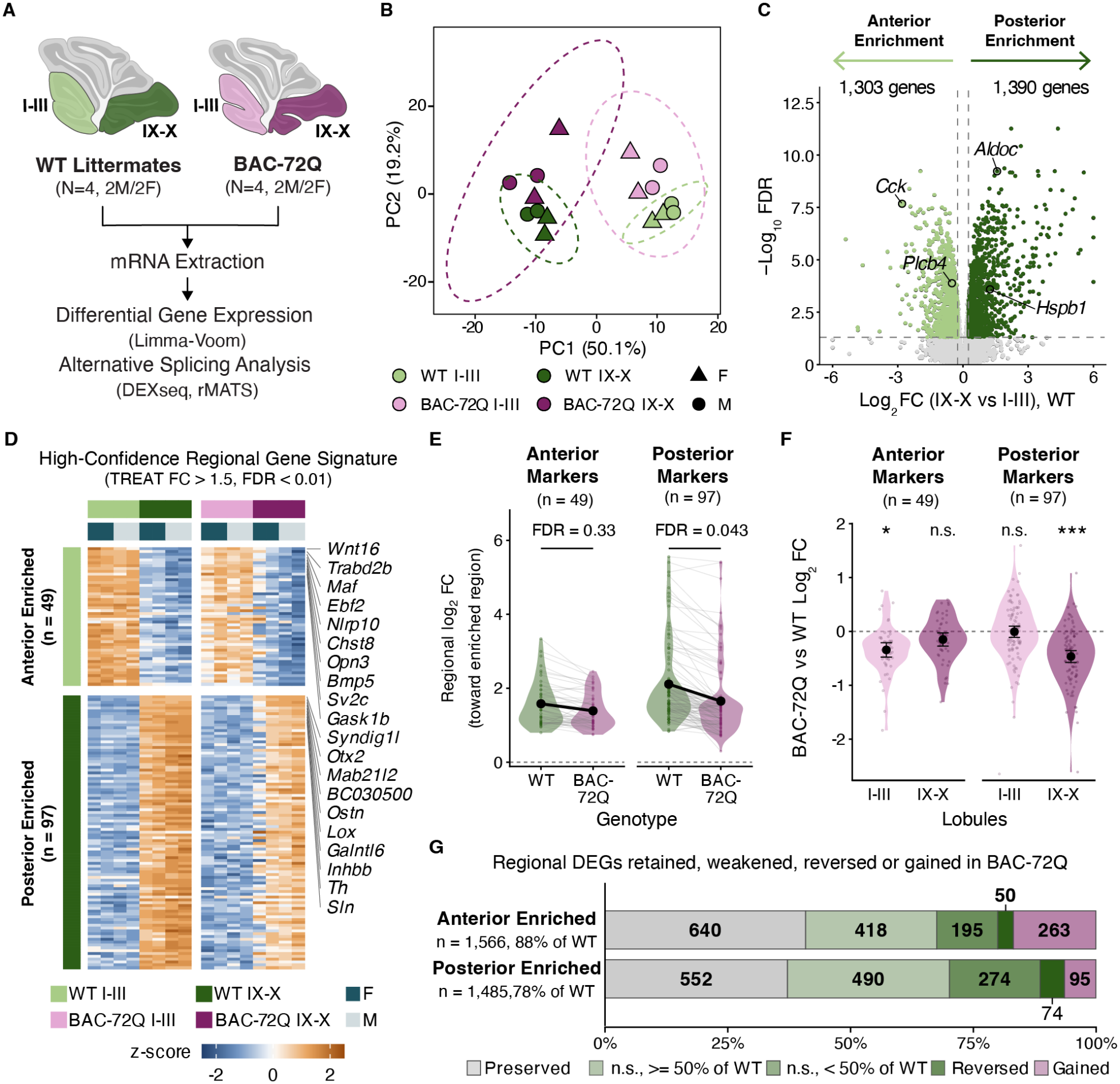
Paired regional RNA-seq recapitulates regional transcriptional heterogeneity of the cerebellar vermis. **(A)** Anterior (lobules I-III) and posterior (lobules IX-X) cerebellar vermis were dissected from the same BAC-72Q mice and wild-type (WT) littermates at 12 weeks of age (n = 4 per genotype, 2M/2F). mRNA was isolated and sequenced for differential gene expression and alternative splicing analysis. **(B)** Principal components analysis (PCA) of the top 10% of most variable genes (mean CPM ≥ 20) after removing sex and batch effects. Each point is one sample. Ellipses show 95% normal confidence regions for each group. Color depicts region and genotype while shape distinguishes biological sex. **(C)** Volcano plot of regional differential gene expression in WT mice. Dashed lines indicate significance thresholds( FDR < 0.05, |Log_2_FC|≥ 0.25). The number of DEGs significantly enriched in each region is noted. Select previously identified region-specific genes are annotated. **(D)** Expression of the high-confidence regional signature: 49 anterior-enriched and 97 posterior-enriched genes that differ more than 1.5-fold between lobules I-III and IX-X (TREAT, FDR < 0.01). The regional effect used for selection was averaged across genotypes. Values are row z-scores of voom log2 CPM. Columns are individual samples grouped by genotype and region, with sex shown above. The 10 genes with the largest regional difference in each block are labeled. **(E)** Regional Log_2_ FC of each signature gene in WT and BAC-72Q mice. Values are signed so that positive values indicate enrichment in the gene’s own region. Gray lines connect the same gene, and black points show the mean. P, genotype by region interaction for each gene set (fry). **(F)** BAC-72Q vs. WT Log_2_ FC of each signature gene within lobules I-III and IX-X. Black points and bars show the mean and 95% CI across genes. P, directional gene set test within each region (fry). n.s., P > 0.05. **(G)** Proportion of regional DEGs that were preserved, weakened, reversed or gained in BAC-72Q mice, shown separately for anterior-enriched (higher in I-III) and posterior-enriched (higher in IX-X) genes. Preserved, significant in both genotypes. n.s., no longer significant in BAC-72Q mice, with a regional Log_2_ FC at least half (≥ 50%) or less than half (< 50%) of WT. Reversed, opposite regional direction in BAC-72Q mice. Gained, significant only in BAC-72Q mice and assigned by their regional direction in BAC-72Q mice. Numbers within bars are gene counts. n, total regional DEGs in either genotype. % of WT, median BAC-72Q to WT ratio of regional Log_2_ FC among WT regional DEGs. Differential expression was assessed with limma-voom with mouse as a blocking factor, adjusting for sex and batch. FDR by Benjamini-Hochberg correction. * FDR < 0.05, ** FDR < 0.01, *** FDR < 0.001. See also Figure S1 and Table S1.

Sampling both regions from each mouse controlled for between-animal variability and allowed a direct test of whether regional differences change with genotype. These lobules lie at opposite ends of the vulnerability gradient in SCA2 in patients, with the anterior lobe preferentially atrophied and the flocculonodular lobe comparatively spared^31,32^. Compared with dissections dividing the vermis at the primary fissure^24^, our strategy maximizes the regional contrast against which to measure the effects of mutant ATXN2.

Principal component analysis (PCA) of the top 10% most variable genes separated samples by region along PC1 (50.1% of variance, region R^2^ = 0.95) and by genotype along PC2 (19.2% of variance, genotype R^2^ = 0.63) (Figure 1B), indicating that region contributed more to transcriptional variation than genotype at this stage. We identified 2,693 differentially expressed genes between the posterior and anterior vermis of our WT mice (FDR < 0.05, |Log_2_ fold change (FC)| ≥ 0.25), of which 1,390 were enriched posteriorly and 1,303 anteriorly (Figure 1C and Table S1). Zonal markers confirmed accurate microdissection, with higher *Aldoc* expression in lobules IX-X and higher *Plcb4* in lobules I-III (Figures 1C and S1A-B). Cell-type identity markers from a single-cell cerebellar atlas^9^ placed Aldoc-positive Purkinje cell and unipolar brush cell identity markers higher in the posterior vermis and Aldoc-negative Purkinje cell markers higher in the anterior vermis (Figure S1C). After normalization to pan-Purkinje cell markers, Aldoc-positive markers were 2.1-fold higher and Aldoc-negative markers 37% lower in the posterior vermis of our WT mice (Figure S1D and Table S1), confirming the expected anatomical difference in Purkinje cell subtype composition.

To test whether intrinsic transcriptional differences are maintained in BAC-72Q mice, we defined a high-confidence regional signature of 49 anterior-enriched and 97 posterior-enriched genes (TREAT FC > 1.5, FDR < 0.01, selected without reference to genotype) (Figure 1D, see Methods). In BAC-72Q mice, the regional difference of posterior-enriched genes was 27% smaller (ΔLog_2_ FC = -0.46, FDR = 0.043), whereas that of anterior-enriched genes was not significantly changed (FDR = 0.33) (Figure 1E). Posterior-enriched genes decreased only in their own region, by 28% in lobules IX-X (FDR = 0.0063) with no change in lobules I-III (FDR = 0.9). Anterior-enriched genes also decreased in their own region, by 21% in lobules I-III (FDR = 0.021), with a smaller, non-significant decrease in lobules IX-X (FDR = 0.29) (Figure 1F). These decreases exceeded those of expression-matched non-regional genes (Table S1). Thus, mutant ATXN2 reduced regionally enriched genes mainly in the region where they are normally enriched, most clearly in the posterior vermis, without significantly altering the expression of the other region’s genes.

The same trend extended beyond the core regional signature. Of 2,693 anterior- or posterior-enriched genes in WT mice, 1,551 (56%) were no longer significant or reversed in BAC-72Q mice, more often among posterior-enriched (60%) than anterior-enriched genes (51%) (Figure 1G). Regional differences in BAC-72Q mice were 68% of WT for posterior-enriched and 84% for anterior-enriched genes, further suggesting reduced rather than complete disruption of intrinsic spatial heterogeneity (Figure 1G).

### Mutant ATXN2 alters vermis-distinct synaptic, metabolic and RNA processing programs

Mutant ATXN2 altered more genes in the posterior than in the anterior vermis (lobules I-III: 386; IX-X: 518 DEGs), most of them decreased (63% and 78%) (Figure 2A-B and Table S2). This difference was driven by genes that decreased only in the posterior vermis (Figure 2B). In both areas, interferon and antigen presentation pathways increased, whereas membrane potential regulation and synaptic plasticity pathways decreased (Figure S2). RNA splicing and P-body assembly pathways were amongst the most strongly increased signatures in the posterior vermis of BAC-72Q mice and did not change significantly in the anterior vermis (Figure S2). This was paralleled by a decrease in pathways critical for calcium ion transport and glutamatergic synaptic transmission in the posterior vermis. Mitochondrial translation decreased selectively in the anterior vermis alongside a notable elevation in angiogenesis-related gene pathways (Figure S2).

**Figure 2.**
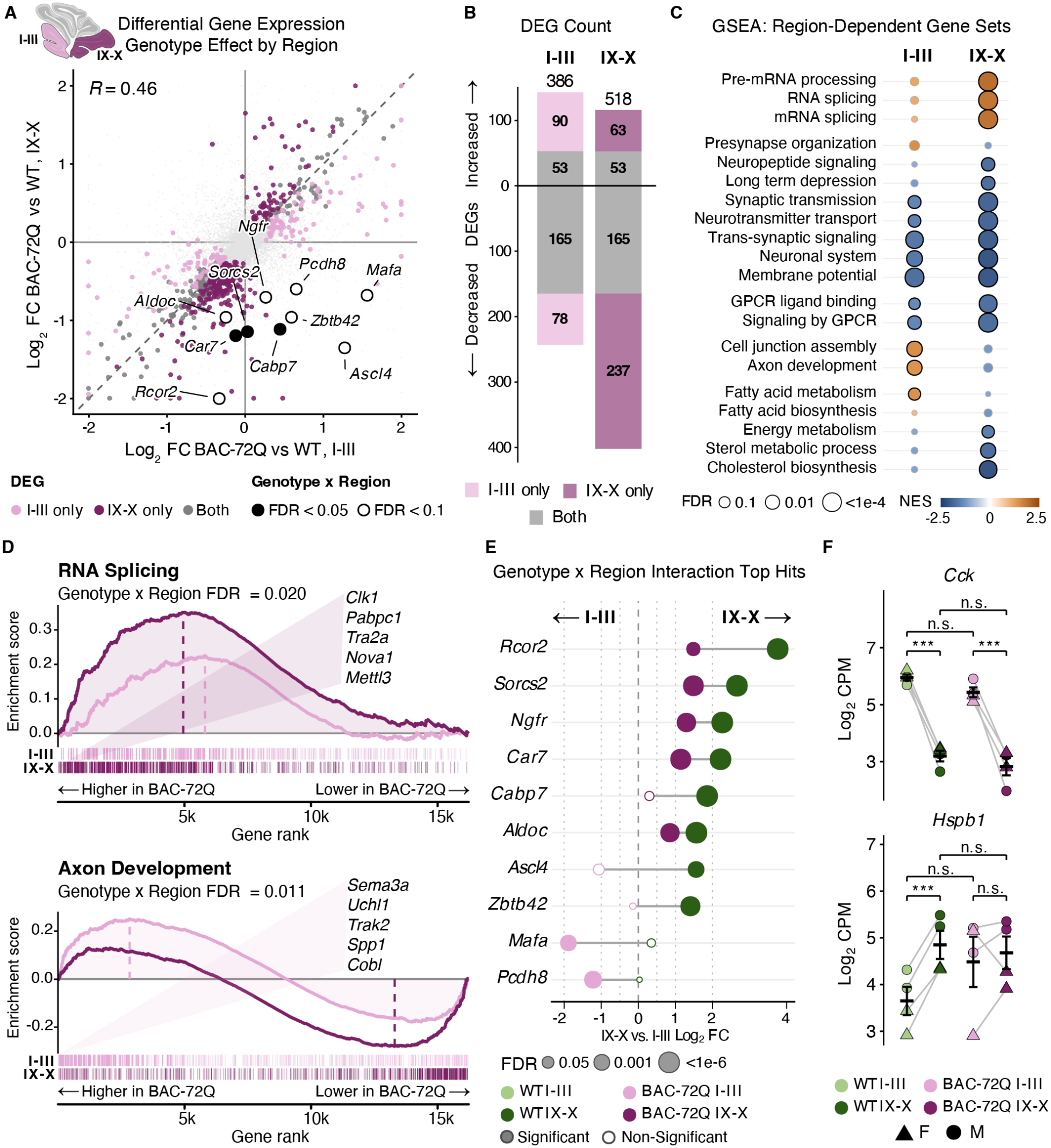
Region-dependent transcriptional responses to mutant ATXN2 in the cerebellar vermis. **(A)** Scatterplot of the effect size for BAC-72Q vs. WT mice in lobules I-III (x-axis) and IX-X (y-axis) for all expressed genes. Color, differentially expressed genes (DEGs, FDR < 0.05, |Log_2_FC| ≥ 0.25) in I-III only, IX-X only, or both regions. Labels, genes with a genotype by region interaction (filled, FDR < 0.05, open, FDR < 0.1). Dashed line, equal effects in both regions. Axes are capped at ±2. *R*, Pearson correlation across all genes. **(B)** Number of DEGs increased or decreased in BAC-72Q mice in each region. Numbers above bars, total DEGs per region. Both, DEGs changed in the same direction in the two regions. **(C)** Gene set enrichment analysis (GSEA) of BAC-72Q vs. WT mice in each region, shown for selected gene sets with a genotype by region interaction (FDR < 0.1). Color, normalized enrichment score (NES), with orange indicating higher and blue indicating lower expression in BAC-72Q. Dot size, FDR within each region. Black outlines, FDR < 0.1). **(D)** GSEA enrichment curves for RNA splicing and axon development in I-III and IX-X. Genes are ranked from higher to lower expression in BAC-72Q vs. WT mice. Ticks, positions of gene set members. Dashed lines, maximum enrichment score. Selected top 5 leading edge genes are annotated. FDR, genotype by region interaction. **(E)** Regional Log2FC (IX-X vs. I-III) in WT (green) and BAC-72Q (purple) mice for the ten genes with a genotype by region interaction (FDR < 0.1). Dark and light shades, higher expression in IX-X and I-III, respectively. Dot size, FDR for the regional difference (lobules IX-X vs. I-III). **(F)** Expression of *Cck* and *Hspb1* in each mouse. Lines connect the two regions of each mouse. Mean ± SEM. Brackets, FDR for differences between regions within each genotype and between genotypes within each region. ***FDR < 0.001. n.s., not significant. See also Figures S2-S5 and Table S2.

Because these within-region comparisons do not directly test whether the regions differ, we next performed Gene Set Enrichment Analysis (GSEA) on the genotype-by-region interaction (Figures 2C and S3). Most pathways exhibited decreased expression in the posterior vermis relative to the anterior, whereas RNA splicing, DNA repair and leukocyte-mediated immune pathways shifted toward increased expression (Figure S3). RNA splicing increased more strongly in the posterior than in the anterior vermis (interaction FDR = 0.020) (Figure 2C-D, Table S2). This reflected modest, coordinated increases across RNA processing genes, such as *Tra2a*, *Nova1, and Mettl3*, rather than large changes in individual genes (Figure 2D). *Pabpc1*, which binds ATXN2 directly^45^, increased in both regions (Figure S4D). Because ATXN2 is itself an RNA-binding protein that regulates mRNA stability and translation^33–37^, this suggests that RNA processing is altered in a region-specific manner in SCA2.

In parallel, membrane potential regulation, trans-synaptic signaling, synaptic transmission, neurotransmitter transport, and GPCR signaling decreased in both regions, more strongly in the posterior vermis. In contrast, neuropeptide signaling, energy metabolism, sterol metabolism and cholesterol biosynthesis decreased in the posterior vermis only. Axon development (Figure 2D; interaction FDR = 0.011), fatty acid metabolism and cell junction assembly pathways increased selectively in the anterior vermis (Figure 2C, Table S2).

Ten genes showed a genotype-by-region interaction (FDR < 0.1), three at FDR < 0.05 (*Car7*, *Cabp7* and *Sorcs2*) (Figure 2E, S4B, and S5A). Eight were enriched posteriorly in WT mice, and seven of these genes decreased in the posterior vermis of BAC-72Q mice without significant change in the anterior vermis (Figures 2E and S5A). The other two, *Pcdh8* and *Mafa*, increased anteriorly. *Cabp7, Ascl4 and Zbtb42* showed the most complete loss (Figure 2E). CaBP7, encoded by *Cabp7*, is a neuronal calcium sensor that regulates trafficking from the Golgi, and *Car7* and *Sorcs2* support GABAergic signaling and NMDA receptor trafficking, respectively. Together with their expression in Purkinje cells, and enrichment in the Aldoc-positive subtypes (Figures S5B-C) and a 1.9-fold posterior decrease in *Aldoc* itself, this suggests that mutant ATXN2 reduces synaptic genes of Aldoc-positive Purkinje cells selectively in the posterior vermis. More broadly, genes decreased in BAC-72Q mice were enriched for Purkinje and granule cell genes in both regions, whereas genes increased in the posterior vermis were enriched for microglial genes (Figures S5D-E).

Of the 47 protein-coding genes among the top 50 reported to change in whole-cerebellum studies of BAC-72Q mice^38^, 15 were anteriorly enriched in WT mice and 10 posteriorly (Figure S4A). Of these 25 genes, 14 remained regional in BAC-72Q mice (Table S2). None showed a significant genotype-by-region interaction (Table S2). Preserved genes included *Rgs8*, one of the earliest transcripts reduced in SCA2 models^38^, which was 3.8-fold higher in the anterior vermis. ATXN2 binds RGS8 mRNA to regulate its translation, an interaction impaired by polyglutamine expansion^38^. *Nab2*, an RNA-binding protein and co-regulator of EGR transcription factors^46^, showed the same pattern. In contrast, *Grm4*, which encodes the presynaptic mGluR4 receptor required for parallel fiber–Purkinje cell plasticity and motor learning^47^, was no longer regionally enriched. Thus, even where mutant ATXN2 acts similarly across regions, intrinsic regional differences in disease-relevant genes such as *Rgs8*, whose loss promotes mGluR1 hyperexcitability in SCA2^38^, may shape regional vulnerability.

We also compared our data with regional genes reported in SCA1 knock-in mice^24^ and with known ATXN2 interactors (Figures S4C-D). Of 14 genes reported as posteriorly enriched in SCA1, 10 were also posteriorly enriched in our WT mice, whereas none of the 12 reported anteriorly enriched genes differed between regions. Among 17 ATXN2 interactors, only *Rbfox1*, which encodes a splicing regulator, differed between the anterior and posterior vermis in WT mice.

Genes linked to Purkinje cell vulnerability and SCA2 were also regionally enriched in WT mice. *Hspb1*, encoding the small heat shock protein HSPB1 associated with posterior Purkinje cell resistance to degeneration^19,48,49^, was enriched posteriorly. *Cck*, whose receptor activation protects Purkinje cells in SCA1 and SCA2 mouse models^50^, was enriched anteriorly. (Figure 2F). In BAC-72Q mice, *Cck* remained anteriorly enriched, whereas *Hspb1* enrichment was no longer significant, with higher but variable expression in the anterior vermis that did not differ significantly from WT.

Thus, mutant ATXN2 attenuates the transcriptional distinction between the anterior and posterior vermis and alters synaptic, metabolic, and RNA processing programs differently in each region.

### Mutant ATXN2 attenuates posterior Purkinje cell-related gene programs

We next performed hdWGCNA (co-expression modules by network analysis) of Purkinje cells using the cerebellar atlas from Kozareva et al.^9^, scoring each module in the bulk data using its top 50 hub genes (Table S3). Of the 12 modules, M1, M2, and M8 differed most between anterior and posterior lobules in the atlas (Figure 3A and Table S3). M1 and M8 were enriched posteriorly. M1 hub genes included the Aldoc-positive Purkinje cell markers *Aldoc* and *Slc1a6*. M8 genes were enriched for neuron projection and postsynaptic density components (Table S3). M2, whose hub genes included the Aldoc-negative Purkinje cell markers *Plcb4* and *Ebf2*, was enriched anteriorly (Figure 3A, 3C). Our wild-type data retained the same regional patterns (Figure 3B).

**Figure 3.**
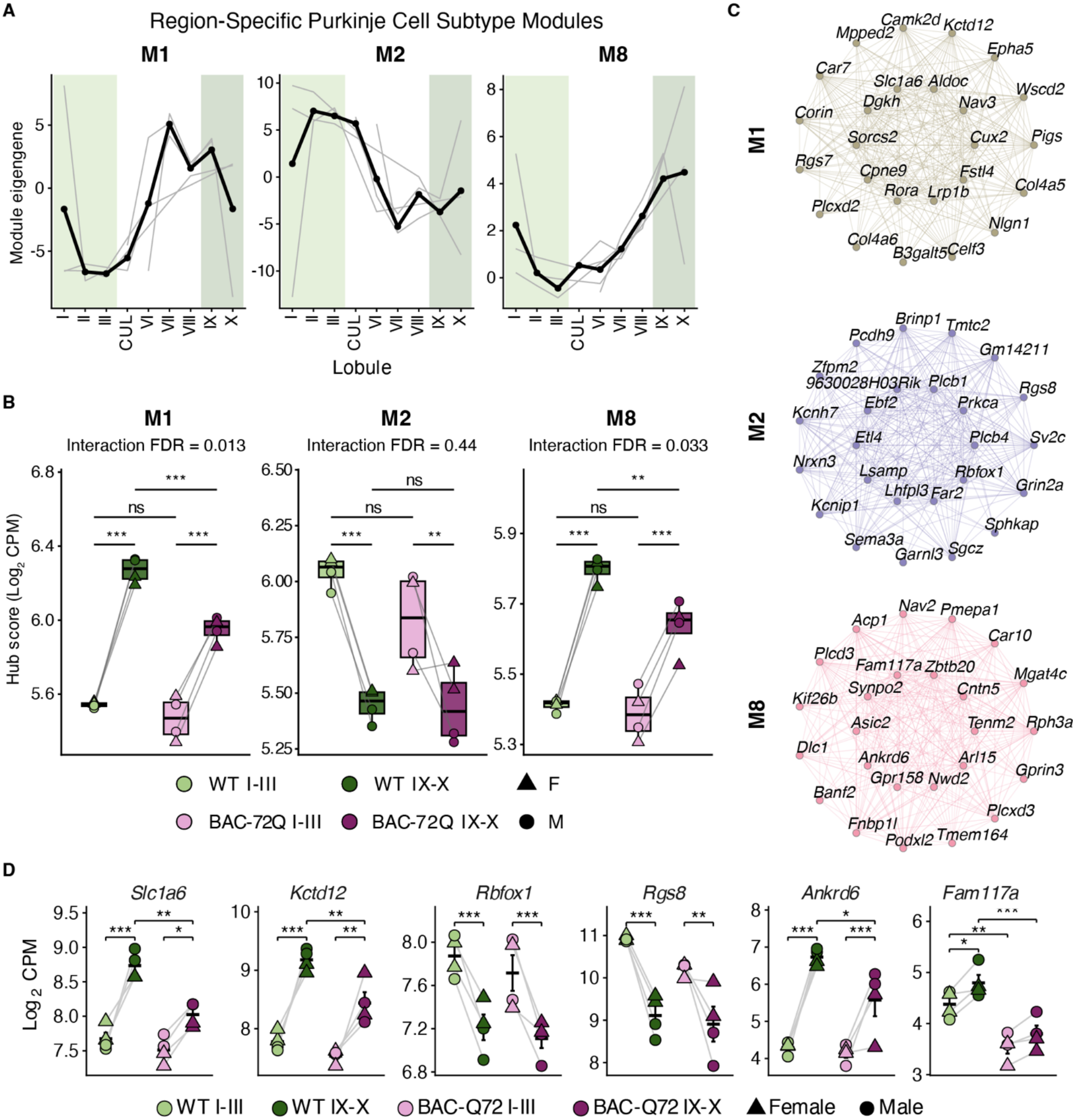
Posterior Purkinje cell co-expression modules are attenuated in BAC-72Q mice. **(A)** Eigengenes of Purkinje cell co-expression modules M1, M2 and M8 (hdWGCNA) across lobules of a single-nucleus cerebellar atlas^9^. Gray lines show individual atlas samples, and black lines show the mean. Shading marks lobules I-III and IX-X, the regions dissected for bulk RNA-seq. **(B)** Hub score (mean log_2_ CPM of the top 50 hub genes by kME) for M1, M2 and M8 per mouse. Boxes show the median and interquartile range, whiskers the range, and points individual mice. Gray lines connect the two regions of each mouse. Brackets show limma FDR for lobules IX-X vs I-III within genotype and BAC-72Q vs wild-type within region (ns, not significant, **FDR < 0.01, ***FDR < 0.001). Interaction, genotype by region interaction FDR, corrected across modules. **(C)** Hub gene networks of M1, M2 and M8. The top 10 genes by kME are in the inner ring and the next 15 in the outer ring. Edges show the strongest topological overlap connections. **(D)** Expression of representative hub genes per mouse (log_2_ CPM): *Slc1a6* and *Kctd12* (M1), *Rbfox1* and *Rgs8* (M2), and *Ankrd6* and *Fam117a* (M8). Gray lines connect the two regions of each mouse, and bars show mean ± SEM. Brackets show significant comparisons (*FDR < 0.05, **FDR < 0.01, ***FDR < 0.001). See also Table S3.

In BAC-72Q mice, the posterior enrichment of M1 and M8 was reduced (genotype-by-region interaction FDR = 0.013 and 0.033) through decreased expression in posterior lobules, with no change in anterior lobules. The anterior enrichment of M2 was preserved (interaction FDR = 0.44) (Figure 3B). These modules also contained the genes altered in BAC-72Q mice. M1 genes were over-represented among the regional genes lost in BAC-72Q mice (odds ratio [OR] = 1.5, FDR = 0.004) and among genotype DEGs, most strongly in the posterior vermis (OR = 2.9, FDR < 0.001), and included all five interaction genes detected in the network (*Sorcs2*, *Car7*, *Cabp7*, *Rcor2*, and *Cplx3*; interaction FDR < 0.1). M8 genes were over-represented among posterior DEGs (OR = 2.3, FDR = 0.004; Table S3). Hub genes followed the same patterns (Figure 3D). The posterior-enriched M1 hub genes *Slc1a6*, encoding the Purkinje cell glutamate transporter EAAT4, and *Kctd12*, encoding an auxiliary subunit of GABA-B receptors, and the M8 hub gene *Ankrd6* were decreased in the posterior vermis of BAC-72Q mice. In contrast, the anterior-enriched M2 hub genes retained their regional pattern, including *Rgs8*, one of the earliest transcripts reduced in SCA2 mouse models^38^ (Figure 1F), and *Rbfox1*, a splicing regulator that binds ATXN2^41,42^ and was 1.6-fold higher in lobules I-III (Log_2_ FC = -0.70, FDR = 1.7e-05).

Purkinje cell subtype marker genes from the same atlas gave consistent results. Relative to markers shared by all Purkinje cells, the regional differences in Aldoc-positive and Aldoc-negative markers were reduced by 35 to 40% in BAC-72Q mice (interaction FDR = 0.03 and 0.007). Aldoc-positive markers, including Aldoc itself, were selectively reduced in the posterior vermis (28%, FDR < 0.0001), whereas all Purkinje cell marker sets were modestly reduced in the anterior vermis (Figure S1A, S1C, and S1D, Table S1). These findings are similar to the zebrin-II subtype dysregulation in SCA7 mice and reported loss of zebrin-II striping in SCA2 and other polyglutamine ataxia models^23^. Together, mutant ATXN2 preferentially reduces posterior Purkinje cell gene programs while the anterior enrichment of the M2 network is preserved.

### Regional differences in alternative splicing contribute to normal cerebellar heterogeneity beyond gene expression

To determine whether regional identity extends to splicing, we first compared the anterior and posterior vermis of the WT cerebellum using two complementary approaches. rMATS uses junction-spanning reads to quantify five predefined event types (skipped exons, alternative 5’ and 3’ splice sites, mutually exclusive exons, and retained introns), whereas DEXSeq tests differential usage of every annotated exon bin, including exons used by alternative promoters and polyadenylation sites. As a result, the two methods often identify different genes and using more than one is recommended^51,52^. rMATS identified 2,196 regional splicing events in 1,342 genes (FDR < 0.05, |ΔPSI| ≥ 0.1) (Figure 4A and Table S4). Skipped exons were the most common regional event and were over-represented relative to all tested events. Alternative 3’ splice sites were under-represented (Figure 4B).

**Figure 4.**
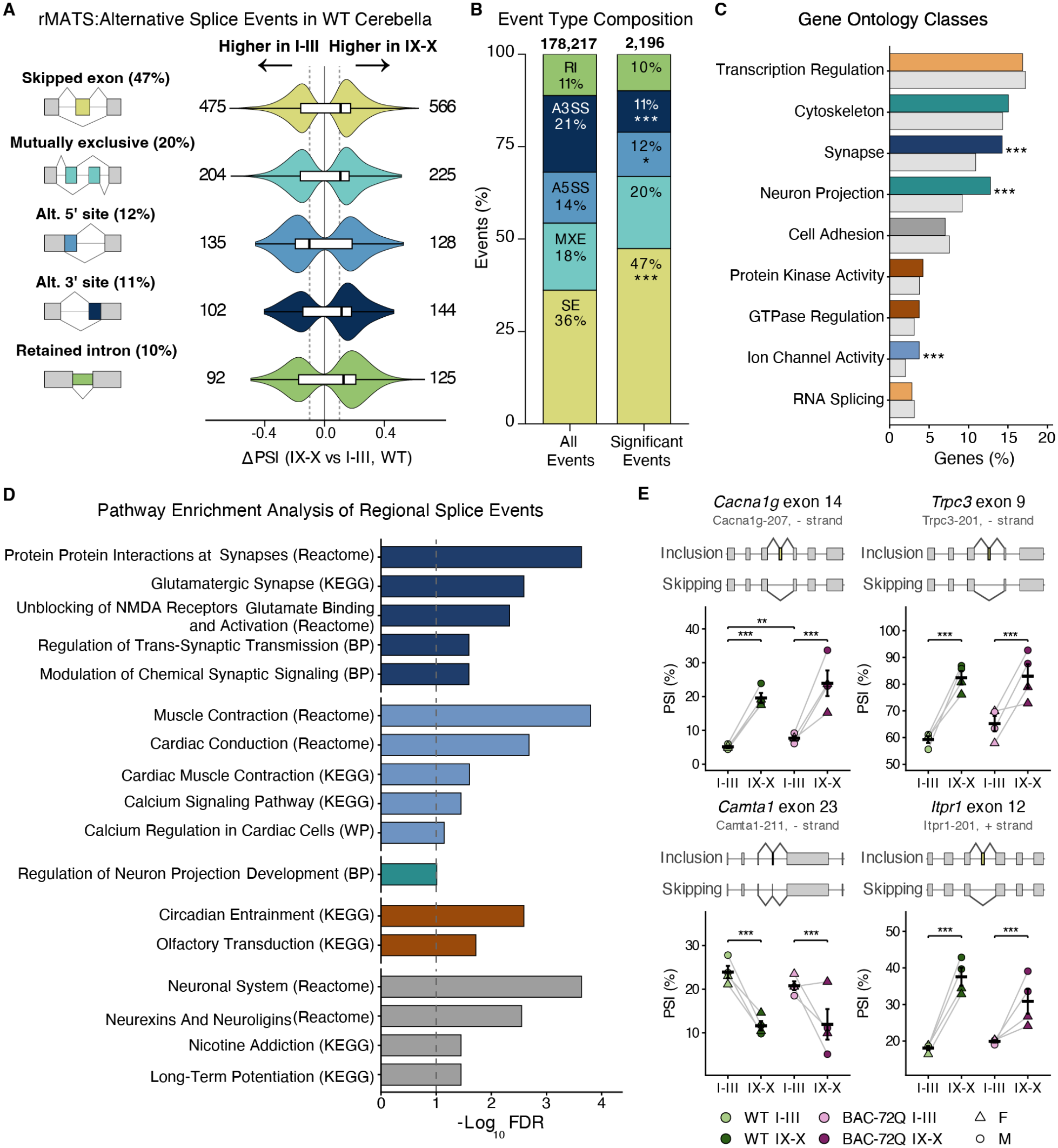
Regional alternative splicing programs in the wild-type cerebellum targets synaptic and ion channel genes. **(A)** WT regional rMATS events by event type, split by the region with higher inclusion. Regional events: FDR < 0.05, |ΔPSI| ≥ 0.1. Schematics show each event type, with the alternative region in color. Violins show ΔPSI (IX-X minus I-III) with box plots overlaid. Dashed lines, |ΔPSI| = 0.1. **(B)** Event type composition of all tested events (n = 178,217) and of WT regional events (n = 2,196). Stars mark event types over- or under-represented among regional events (Fisher’s exact test, Benjamini-Hochberg corrected). **(C)** Percentage of regionally spliced genes (color) and background genes (grey) in broad GO classes. Background: expressed genes with at least one tested rMATS event. Fisher’s exact test, Benjamini-Hochberg corrected. **(D)** Pathway over-representation among regionally spliced genes against the same background, using GO biological process, KEGG, Reactome and WikiPathways. Hypergeometric test, Benjamini-Hochberg corrected within each library. Terms with FDR < 0.05 are grouped by functional category, with up to three terms per library in each category. Bars show −Log_10_ FDR. **(E)** Example regional events in *Cacna1g* exon 14, *Trpc3* exon 9, *Camta1* exon 23 and *Itpr1* exon 12. Constitutive exons are grey and the alternative region is in the event color. Data are mean ± SEM, n = 4 mice per genotype (2 female, 2 male). *FDR < 0.05, **FDR < 0.01, ***FDR < 0.001, ns, not significant. See also Figures S6 and S7 and Tables S4.

DEXSeq identified 2,597 differential exon bins (FDR < 0.05, |Log_2_ FC| ≥ 0.25) in 1,523 genes (Figure S6D and Table S4). Regional bins were over-represented in the first exon of a gene (52% of regional bins, 29% of all bins, OR = 2.74), possibly reglecting regional differences in promoter usage (Figure S6E). Most genes with regional splicing were not differentially expressed between regions (rMATS: 77%; DEXSeq: 75%) (Figure S6A, S6C and S6F). Regionally spliced genes were still more likely to be differentially expressed than other genes (23% vs 16%, OR = 1.73 after adjusting for expression level and the number of events tested) (Figure S6C). However, the size of a splicing change was unrelated to the size of the expression change in the same gene (Figure S6B). The two methods agreed more than expected by chance at the gene level (281 genes, OR = 2.3) and at the pathway level (16 of 20 significant terms) (Figure S6G-I). We therefore focused on rMATS, which resolves the specific splicing event.

Regionally spliced genes were enriched in the synapse, neuron projection and ion channel activity GO classes (Figure 4C). Pathway analysis identified synaptic terms, including glutamatergic synapse (e.g., *Gria2, Grin1*, *Gnas*), protein-protein interactions at synapses, and neurexins and neuroligins. Other enriched pathways included those related to calcium signaling and membrane excitability (e.g., *Cacna1a, Cacna1g, Kcnd3*), as well as synaptic vesicle docking and priming (e.g., *Snap25, Syt7*) (Figure 4D and Table S4). SynGO annotation showed a particularly strong enrichment in both postsynaptic and presynaptic compartments with regional events in genes such as *Snap25*, *Syt7* and *Cacna1e* (Figure S7A). Regionally spliced genes included more spinocerebellar ataxia genes than predicted by chance (9 of 32, OR = 3.3, P = 0.005), including *Cacna1a* (SCA6), *Prkcg* (SCA14), *Itpr1* (SCA15), *Kcnd3* (SCA19/22), and *Trpc3* (SCA41^53^)^54^, and multiple components of the mGluR1 signaling pathway central to Purkinje cell plasticity, including *Grm1*, *Itpr1*, *Homer3*, and *Trpc3* (Figure S7B).

Several regional splice events occurred in genes with established roles in Purkinje cell function. These events were consistent across individual mice and were also present in BAC-72Q mice (Figure 4E). *Cacna1g* exon 14 inclusion was higher in the posterior vermis This exon of the T-type calcium channel Cav3.1 modulates channel inactivation and is preferentially skipped in the cerebellum^55^, suggesting this cerebellum-specific program also varies across lobules. *Trpc3* exon 9 inclusion was also higher in the posterior vermis (ΔPSI = 0.24, FDR < 1e-16), suggesting a lower proportion of the TRPC3c isoform, a cerebellum-enriched isoform that lacks exon 9 and has enhanced calcium conductance^56,57^. Its higher proportion in the anterior vermis is consistent with stronger TRPC3-dependent signaling in Aldoc-negative Purkinje cells, enriched in the anterior lobules^56–58^. Altered splicing of this exon has also been described in mouse models of SCA1, SCA3, and SCA7^43^. In contrast, *Camta1* exon 23 inclusion was higher in the anterior vermis (ΔPSI = -0.21, FDR < 1e-16). *Camta1* encodes a calcium-responsive transcription factor required for Purkinje cell survival, and its loss causes ataxia in mice and humans^59,60^. RNA splicing thus distinguishes the two regions, mainly through distinct synaptic programs beyond what would be predicted by differential gene expression signatures alone.

### Mutant ATXN2 reorganizes regional splicing of synaptic and ion channel genes

Splicing dysregulation is an early, repeat length-dependent feature of SCA1, SCA3 and SCA7 mice, preceding detectable transcriptional changes^61^. Whether disease-driven splicing changes differ between cerebellar regions has not been explored. Given the posterior increase in mRNA splicing gene sets in BAC-72Q mice (Figure 2C-D), we examined splicing between regions within each genotype and between genotypes within each region, using DEXSeq to test exon usage and rMATS to test splicing events (rMATS: FDR < 0.05, |ΔPSI| ≥ 0.1; DEXSeq: FDR < 0.05, |Log_2_ FC| ≥ 0.25) (Figures 5A and S8).

**Figure 5.**
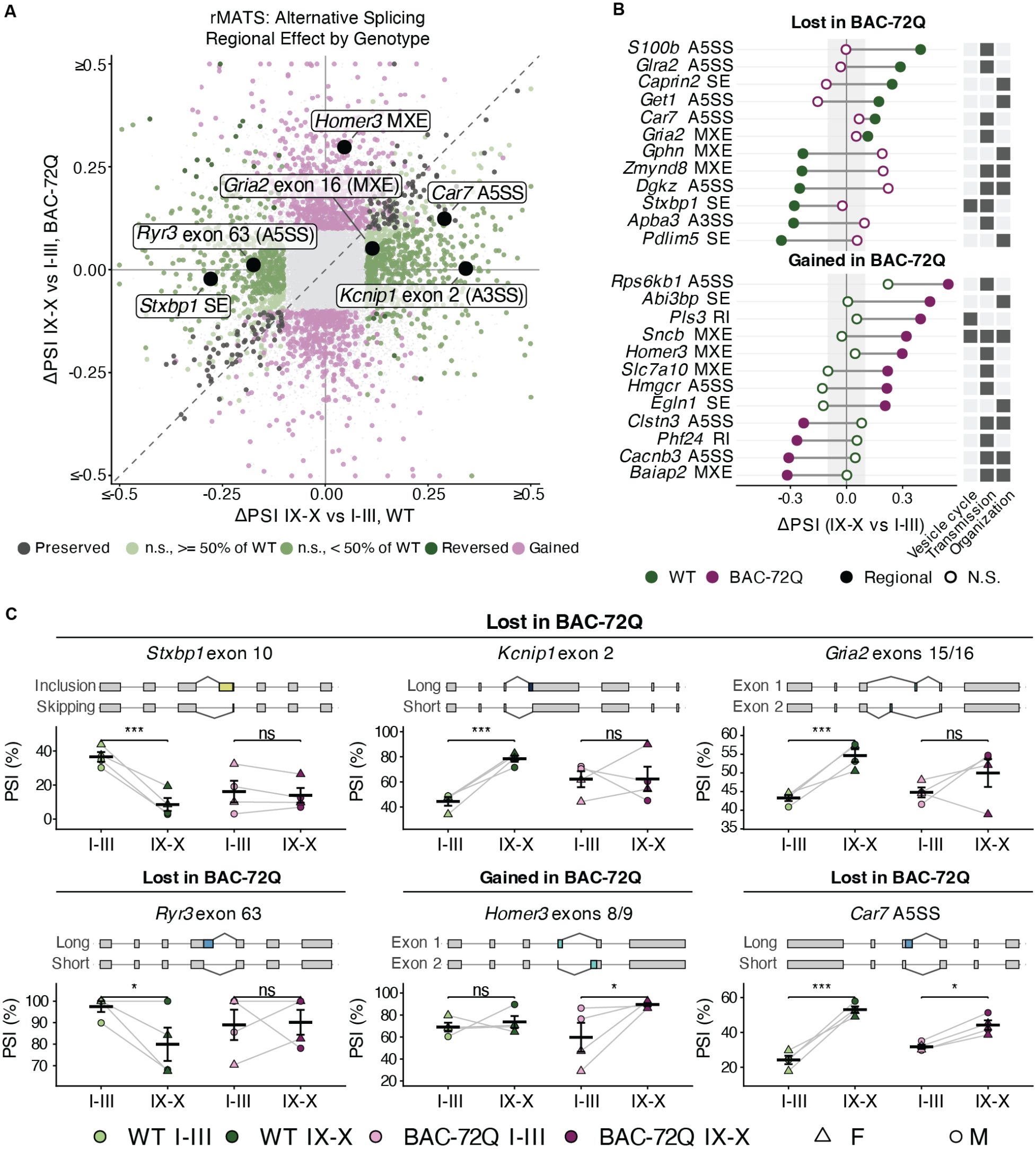
Regional alternative splicing is disrupted in the BAC-72Q cerebellum. **(A)** Regional ΔPSI (IX-X minus I-III) of rMATS events detected in both WT and BAC-72Q mice. Regional events: FDR < 0.05, |ΔPSI| ≥ 0.1. Preserved or reversed, regional in both genotypes in the same or opposite direction. Gained, regional only in BAC-72Q. n.s., regional only in WT, split by whether BAC-72Q kept ≥ 50% of the WT ΔPSI in the same direction. Grey, not regional in either genotype. Black, labeled examples. Dashed line, equal ΔPSI. Values beyond ± 0.5 are shown at the axis limits. r, Pearson correlation. **(B)** Regional ΔPSI of events lost or gained in BAC-72Q in synaptic genes. Grey band, |ΔPSI| < 0.1. Dark squares, membership in GO terms for synaptic vesicle cycle, synaptic transmission or synapse organization. One event per gene and 12 genes per class are shown, comprising qualifying genes from (C) and those with the largest ΔPSI difference between genotypes. **(C)** Example events. Top: exon structure, 5′ to 3′, with the alternative region in color and introns not to scale. Bottom: PSI per mouse, with lines joining regions from the same mouse. Brackets, rMATS FDR for IX-X vs I-III. Mean ± SEM, n = 4 mice per genotype (2F, 2M). *FDR < 0.05, **FDR < 0.01, ***FDR < 0.001, ns, not significant. A3SS/A5SS, alternative 3′/5′ splice site. MXE, mutually exclusive exons. RI, retained intron. SE, skipped exon. See also Figures S8 and S9, and Table S5.

Most regional splicing differences detected in wild-type mice were no longer significant in BAC-72Q mice. Of the 2,565 exon bins that differed regionally in WT mice and could be tested in both genotypes (DEXSeq), 1,923 (75%) were no longer significant between regions in BAC-72Q mice (Figure S8C-D). Of the 1,421 WT regional splicing events that could be tested in both genotypes, 1,242 (87%) were no longer significant (Figures 5A and S8B-C). Most of the remaining 179 events kept the same regional direction in BAC-72Q mice (Figure 5A). Regional skipped exons were lost more than gained in BAC-72Q mice (601 lost, 450 gained, FDR = 1.8e-05), whereas lost and gained events were similar for the other event types (Figure S8B). Genes with lost regional events were enriched for protein interactions at synapses and NMDA receptor activation (FDR < 0.05, Figure S9). Lost events in synaptic genes included *Stxbp1*, which functions in synaptic vesicle fusion, and the AMPA receptor subunit *Gria2* (Figure 5B-C). In WT mice, inclusion of *Stxbp1* exon 10 was higher in lobules I-III than IX-X, but it was similar between regions in BAC-72Q mice (Figure 5C). Regional splicing was also lost in the potassium channel gene *Kcnip1* and the calcium handling gene *Ryr3* (Figure 5C). Most changes occurred without changes in geneexpression, as 79% of genes with lost or gained regional exon usage showed no change in regional expression. Consistent with this, predicted consequences did not point to transcript loss. Among events in coding sequence, 45% of lost and 46% of gained events were predicted to shift the reading frame, similar to the 49% of other tested events (P = 0.08 and 0.24, Fisher’s exact test, Table S5).

In contrast, 5,154 exon bins and 1,111 splicing events differed between regions only in BAC-72Q cerebella, bringing the total in BAC-72Q mice to 5,796 regional exon bins among bins tested in both genotypes, more than double the 2,565 in WT mice (Figure S8C). These included the mGluR1 scaffold *Homer3*^62^ (Figure 5B-C), the calcium channel subunits *Cacnb3* and *Cacna1b*, the presynaptic gene *Rims1*, and the SCA11 gene *Ttbk2*^63^ (Figures 5B and S8A, Table S5). No pathway was enriched among genes with gained events at FDR < 0.05, although the top nominal terms included synaptic transmission (Figure S9). Few individual changes reached a significant genotype-by-region interaction (8 exon bins, 1 splicing event), so lost and gained describe significance within each genotype rather than a tested difference between genotypes. Of the 8 exon bins, the difference between regions was smaller in BAC-72Q mice for 3 and larger for 5.

Exon usage between genotypes revealed region-specific effects. Mutant ATXN2 altered usage of 260 exon bins in 164 genes in the anterior vermis and 96 exon bins in 65 genes in the posterior vermis (Table S5). Among bins tested in both regions, 24 were altered in both regions, 232 in the anterior vermis only and 71 in the posterior vermis only, the reverse of the pattern for gene expression (386 anterior and 518 posterior DEGs, Figure 2B) and for splicing gene sets, which increased mainly in the posterior vermis (Figure 2C-D). In the anterior vermis, altered genes were enriched for regulation of membrane potential and receptor localization to synapse (Table S5). These included *Kcnip1*, encoding an auxiliary subunit of Kv4 potassium channels, which regulate neuronal excitability. Kcnip1 also lost regional splicing in BAC-72Q mice (Figure 5C). Other altered genes included *Scn1a*, encoding the Nav1.1 sodium channel that supports repetitive firing of Purkinje cells^64^, and *Grid2*, encoding the glutamate receptor delta-2 subunit required for parallel fiber to Purkinje cell synapses^65^ (Table S5). In the posterior vermis, altered genes showed no significant enrichment.

Alongside the reduced transcriptional distinction between regions (Figures 1 and 2), mutant ATXN2 disrupts the regional organization of splicing, with genotype-driven changes in exon usage concentrated in the anterior vermis, in genes that control membrane excitability and synaptic function.

## DISCUSSION

Here we show that mutant ATXN2 weakens the regional specification of the cerebellar vermis at multiple levels before overt neurodegeneration. In wild-type mice, the anterior and posterior vermis differed in gene expression, Purkinje cell subtype signatures and alternative splicing, and splicing differences were largely independent of expression and enriched in synaptic and ion channel genes. In BAC-72Q mice, the transcriptional distinction between regions was reduced with Aldoc-positive and Aldoc-negative Purkinje cell signatures converging. Purkinje cell identity genes decreased in both regions, with Aldoc-positive genes most reduced in the posterior vermis. In parallel, regional splicing differences were attenuated, most clearly for skipped exons, and disease-associated changes in exon usage were concentrated in the anterior vermis. Transcriptional changes were therefore greatest in the posterior vermis, which is relatively spared in patients, whereas splicing changes were greatest in the anterior vermis, which is most affected, and these changes (DEGs vs. splicing) affected largely distinct genes. This dissociation suggests that the magnitude of transcriptional change does not determine regional vulnerability.

Loss of cell identity gene expression is emerging as a common feature of CAG repeat disorders. In Huntington’s disease, striatal projection neurons progressively lose expression of the genes that define their identity, in a CAG length- and age-dependent manner^66–70^, and single-cell studies show that this loss is uneven across neuronal subtypes^66^. In SCA1, Purkinje cell genes that are downregulated early form a coordinated module associated with disease progression^24,50^, and in SCA7, dysregulation of zebrin II subtype genes is the predominant transcriptional signal in Purkinje cells^23^. Our findings place SCA2 within this pattern and add a spatial dimension. In BAC-72Q mice, identity loss occurred at two levels: a decrease in Purkinje cell identity genes in both regions, and a narrowing of the distinction between Purkinje cell subtypes that define cerebellar regions. The distinction is important because a general decrease in Purkinje cell genes could reflect cellular dysfunction or loss, whereas convergence of subtype signatures reflects altered regional specialization in surviving cells, whether as a direct effect of mutant ATXN2 or an adaptive response. Epigenomic changes have been proposed to drive identity loss in CAG repeat disorders^71,72^, and whether a similar mechanism operates in SCA2 remains to be tested.

Two recent studies addressed regional identity in polyglutamine ataxias. In SCA1 mice, bulk sequencing of the cerebellar vermis and hemispheres showed attenuated differences between regions^24^. Our results extend this to SCA2, a disease with the opposite pattern of atrophy^31,32^, suggesting that loss of regional distinction is a shared response to mutant polyglutamine proteins rather than a reflection of where degeneration later occurs. We identified more regionally distinct genes than reported in SCA1 mice^24^, likely as a result of our dissection of lobules I-III and IX-X and a paired experimental design, rather than dividing the vermis at the primary fissure, removing between-animal variability from regional comparisons. Unlike the SCA1 study, we also examined splicing, which revealed regional differences that expression alone does not capture. Bartelt et al. showed loss of zebrin II striping in SCA2 and other polyglutamine ataxia mice and identified zebrin subtype dysregulation by single-nucleus sequencing in SCA7^23^. Their SCA2 evidence was histological, in a Purkinje cell-specific transgenic model, and quantified in a single posterior lobule. Our data provide the transcriptional counterpart in a full-length model expressed from the endogenous *ATXN2* promoter and show where convergence is strongest.

Although both regions shifted toward each other, the larger shift occurred in the posterior vermis, the region relatively spared in patients^31,32^. Transcriptional loss of zebrin identity therefore does not by itself predict regional vulnerability, consistent with evidence that zebrin identity alone does not explain patterns of Purkinje cell degeneration. Instead, vulnerability may depend on how each region relies on, and responds to, normal ataxin-2 function. Several genes previously linked to SCA2 pathogenesis were regionally patterned at baseline. Most notably, *Rgs8*, whose translation is directly regulated by ATXN2 and whose loss has been proposed to drive a hyperexcitable mGluR1-ITPR1 signaling axis in SCA2^38^, was enriched transcriptionally in the anterior vermis. Together with the anterior enrichment of phosphatidylinositol signaling genes and the stronger mGluR1-PLCβ4-TRPC3 signaling of Aldoc-negative Purkinje cells^15,58^, this suggests that anterior Purkinje cells may depend more heavily on regulators of mGluR1 signaling, so that loss of *Rgs8* in SCA2 could have greater consequences in the anterior vermis. The posterior enrichment of *Hspb1*, a modifier of Purkinje cell vulnerability^19,49^ was also lost in BAC-72Q mice. However, this reflected the higher and more variable expression in the anterior vermis rather than reduced expression posteriorly. Because HSPB1 is a stress-inducible chaperone, this pattern may reflect an early stress response in the vulnerable anterior vermis rather than a loss of protection in the posterior vermis.

To our knowledge, this is the first comparison of alternative splicing between cerebellar regions in normal and diseased cerebella. Disease-associated exon usage changes in the anterior vermis affected genes controlling membrane excitability and synaptic plasticity, including *Scn1a*, *Grid2* and *Kcnip1*. Because the posterior vermis showed more expression changes in the same samples, this difference is unlikely to reflect lower statistical power. Several features could explain anterior sensitivity. Aldoc-negative Purkinje cells, which predominate anteriorly, fire at higher rates and activity-dependent splicing could make them more sensitive to mutant ATXN2. The splicing regulator and ataxin-2 binding partner *Rbfox1* was also enriched anteriorly. Conversely, splicing gene sets increased only in the posterior vermis, where exon usage changed least, and may buffer exon usage against mutant ATXN2, although this could also reflect a broader stress response. The mGluR1 pathway emerged at both levels, with *Rgs8* enriched anteriorly and *Grm1*, *Itpr1* and *Trpc3* regionally spliced, suggesting that regional regulation of this pathway may shape where Purkinje cells are most vulnerable.

Most genes with altered exon usage (∼80%) showed no change in expression, yet both layers affected genes regulating membrane potential and synaptic plasticity. Expression and splicing therefore converge on Purkinje cell excitability and synaptic function largely through different genes. Studies measuring expression alone, including most whole-cerebellum studies of SCA models, may underestimate these effects and mix distinct regional responses. Deep bulk sequencing provided the junction coverage needed to quantify exon usage, which commonly used 3’-biased single-nucleus methods cannot resolve, making region-resolved bulk sequencing a practical complement to single-cell approaches.

Purkinje cell-enriched single-nucleus sequencing of individual lobules could determine whether convergence reflects loss of subtype identity, shifts in subtype proportions or loss of specific subpopulations. Long-read and spatial isoform sequencing could test whether anterior exon usage changes arise in Aldoc-negative Purkinje cells and identify the regulators involved. A time course and comparison with SCA models that have opposite patterns of atrophy would distinguish changes that precede degeneration from those in spared regions. Region-specific splicing events may also serve as candidate readouts for ATXN2-lowering therapies.

Together, our findings show that mutant ATXN2 weakens cerebellar regional identity at transcriptional and post-transcriptional levels before degeneration and identify region-specific splicing of excitability and plasticity genes as a candidate contributor to vulnerability in SCA2.

## RESOURCE AVAILABILITY

### Lead contact

All requests for further information and resources should be directed to the lead contact, Beverly L. Davidson at

### Materials availability

This study did not generate new unique reagents.

### Data and code availability

Bulk RNA-seq data will be deposited at GEO upon publication and processed data, including gene-level count matrices, normalized expression values and differential expression, gene set enrichment, differential exon usage and alternative splicing results, will be deposited at Synapse. Both are publicly available as of the date of publication. Accession numbers are listed in the key resources table.

All original code has been deposited to GitHub and archived via Zenodo and will be publicly available as of the date of publication.

Any additional information required to reanalyze the data reported in this paper is available from the lead contact upon request.

## Acknowledgments

The authors thank Dr. Teodora Orendovici and the rest of the high-throughput sequencing core at CHOP. We also thank Sam Herzog for assistance with running analyses and organizing data, and Drs. Megan Keiser and Luis Tecedor for helpful discussions and insight.

This study was supported by NHGRI T32 HG000046 (A.B.R.), NINDS F31 Ruth L. Kirschstein National Research Service Award F31 NS122297 (A.B.R) and the CHOP Research Institute.

## Author contributions

Conceptualization, A.B.R., and B.L.D.; Methodology, A.B.R.; Software, A.B.R.; Validation, A.B.R.; Formal Analysis, A.B.R., S.P., and G.C.; Investigation, A.B.R. and S.P.; Data Curation, A.B.R. G.C.; Writing – Original Draft, A.B.R.; Writing – Review & Editing, A.B.R. and B.L.D.; Visualization, A.B.R.; Supervision, B.L.D.; Funding Acquisition, B.L.D., A.B.R.

## Declaration of generative AI and AI-assisted technologies in the writing process

During the preparation of this work, the authors used Microsoft Copilot and Grammarly to edit text for grammar, clarity and concision, as well as to check consistency between the text and figures. Claude (Anthropic) was used for preliminary literature review and for suggestions to improve language clarity. After using these tools, the authors carefully reviewed, edited all content and take full responsibility for the content of the publication.

## Supplemental information

Document S1. Figures S1–S8

Table S1.

Table S2.

Table S3.

Table S4.

Table S5.

## EXPERIMENTAL MODEL AND STUDY PARTICIPANT DETAILS

### Animals

The SCA2 BAC-72Q mouse strain (FVB/Tg (ATXN2*72Q)) was obtained from Dr. Stefan Pulst at the University of Utah. BAC-72Q mice express full-length human ATXN2 with 72 CAG repeats under the control of its endogenous promoter on an FVB background^38^. Mice were maintained by crossing hemizygous BAC-72Q mice with wild-type FVB mice, and wild-type littermates were used as controls. All mice were housed in groups of up to five animals per cage and in enriched, temperature-controlled environments with a 12-hour light/ dark cycle. Food and water were provided ad libitum. All mouse protocols were approved by The Children’s Hospital of Philadelphia Institutional Animal Care and Use Committee (IACUC).

## METHOD DETAILS

### Tissue collection and cerebellar lobule dissection

Mice were transcardially perfused with 25 ml of ice-cold 1X PBS containing the transcription inhibitors Actinomycin (5 µg/ml, Sigma Cat No. A1410) and Triptolide (10 µM, Sigma Cat No. T3652) to prevent transcriptional artifacts from dissection. Cerebella were placed dorsally in a brain matrix, and a 1 mm sagittal section was taken from the vermis into 1 ml of perfusion buffer with 0.2 U/µl SUPERase·In RNase Inhibitor (ThermoFisher Cat No. AM2694). Lobules I-III (anterior) and IX-X (posterior) were microdissected under a brightfield microscope, snap-frozen in liquid nitrogen and stored at -80°C.

### RNA-seq library preparation and sequencing

Total RNA was extracted from pooled lobules I-III and IX-X of each mouse using the RNeasy Micro Kit (Qiagen Cat No. 74004). All samples had RIN scores > 8.5 on an Agilent 2100 Bioanalyzer. Libraries were prepared from 100 ng of total RNA using the NEBNext Poly(A) mRNA Magnetic Isolation Module (NEB Cat No. E7490) and the NEBNext Ultra II Directional RNA Library Prep Kit for Illumina (NEB Cat No. E7760), with insert sizes of ∼450 bp. Dual-indexed libraries were pooled and sequenced on an Illumina NovaSeq 6000 S1 flow cell at a depth of ∼100 million paired-end 150 bp reads per sample. Read quality was assessed with FastQC.

### Differential gene expression analysis

Transcript abundances were estimated with kallisto (v0.46.1) against the GRCm39 mouse transcriptome (Ensembl release 105) and summarized to gene-level counts with tximport (v1.32.0). Lowly expressed genes were removed with filterByExpr in edgeR (v4.2.2, min.count = 20), retaining 16,228 genes. Following TMM normalization, counts were modeled with limma-voom (v3.60.6), with sample quality weights modeled by genotype and RNA batch. The design included the four genotype-by-region groups and sex. Mouse was included as a blocking factor because both regions were sampled from each animal (duplicateCorrelation, r = 0.27). Contrasts tested genotype within each region, region within each genotype, and the genotype by region interaction, defined as (BAC-72Q posterior − WT posterior) − (BAC-72Q anterior − WT anterior). Differentially expressed genes were defined by moderated statistics (eBayes) at FDR < 0.05 and |Log2 fold change| ≥ 0.25, and interaction genes at FDR < 0.1.

Genes regionally enriched in WT mice were classified by their regional effect in BAC-72Q mice as preserved (significant, same direction), weakened (not significant, same direction) or reversed (opposite direction). Genes regional only in BAC-72Q mice were classified as gained.

### Principal component analysis

Principal component analysis was performed on Log2 CPM values of the top 10% most variable genes among genes with a mean CPM of at least 20, after removing the effect of sex with removeBatchEffect in limma. Variance explained by region and genotype is the R^2^ of a linear model of each principal component on that variable.

### Regional signature

Signature genes were protein-coding genes that differed between regions by more than 1.5-fold (limma TREAT, FDR < 0.01), using the regional effect averaged across genotypes, with a mean of at least 5 CPM in one group. The effect had to have the same direction in all four WT mice and remain above 1.5-fold when any single mouse was left out. Genes whose within-group variation correlated with choroid plexus, meningeal, blood or brainstem markers (r > 0.7) were excluded.

Genotype effects on the signature were tested with fry in limma, using the differential expression model. FDR was computed across the two gene sets for the interaction, and across the four set-by-region tests within regions. Mean changes were compared with 1,000 sets of non-regional genes matched for expression, with P values adjusted for inter-gene correlation. Sensitivity analyses are reported in Table S1.

### Gene set enrichment analysis

For each contrast, genes were ranked by the limma moderated t-statistic and tested with fgsea (v1.31.6) against MSigDB Hallmark, GO, Reactome and KEGG gene sets of 15 to 500 genes (msigdbr v26.1.0). When several Ensembl IDs shared a symbol, the one with the largest |t| was kept. FDR was computed within each database and contrast, and gene sets were considered significant at FDR < 0.05 unless otherwise stated.

For the genotype x region pathway network, GO and KEGG gene sets with an interaction FDR < 0.2 were compared by the overlap of their leading-edge genes (mean of the Jaccard index and overlap coefficient), excluding KEGG disease pathways. Gene sets were clustered with the Louvain method, separately by direction of the interaction, and similar clusters were merged. RNA processing and DNA repair gene sets were assigned to themes by name, and themes with more than 25 gene sets were subdivided by Ward clustering. Themes were named by the GO term that best represented their members.

### Cell-Type Marker Analysis

Cell-type marker genes were taken from the single-nucleus atlas of the adult mouse cerebellum^9^. (adjusted P < 0.01, Log2 fold change > 1, and detection in at least 20 percent more nuclei than in all other cells). *Aldoc*+ and *Aldoc*- Purkinje cell markers were those not shared with the other group. For each sample, a cell type score was the mean Log2 CPM of the top 50 unique markers^73,74^. *Aldoc*+ and *Aldoc*- scores were normalized by subtracting the score of markers shared by all Purkinje cells. Scores were compared with limma using the same design and blocking as the gene-level analysis, with FDR computed across cell types within each contrast.

### Purkinje cell co-expression modules

Co-expression modules were identified with hdWGCNA (v0.4.12) in Purkinje cells from the wild type atlas^9^, using genes detected in at least 5% of nuclei. Metacells of 25 nuclei were built within each sample and lobule with at least 100 nuclei. A signed network was constructed with soft power 6, a minimum module size of 50 genes and a merge cut height of 0.2. Module eigengenes were harmonized by sample and averaged per sample and lobule. Hub genes were the 50 genes with the highest module connectivity (kME) that were also detected in the bulk data. Hub scores, the mean Log2 CPM of the hub genes in each sample, were compared with limma using the same design and blocking as the gene-level analysis, without sample weights or empirical Bayes moderation. FDR was computed across modules within each contrast.

### Comparison with published gene sets

Genes changed in BAC-72Q cerebellum and genes regional in SCA1 knock-in mice were taken from published studies^23,24^. ATXN2 interactors were obtained from STRING with STRINGdb (v2.16.4, combined score ≥ 0.7)

### Alternative splicing analysis

Reads were aligned to GRCm39 (Ensembl release 105) with STAR (v2.7.3a), and skipped exons (SE), alternative 5’ splice sites (A5SS), alternative 3’ splice sites (A3SS), mutually exclusive exons (MXE) and retained introns (RI) were quantified with rMATS-turbo (v4.1.0). Inclusion was expressed as percent spliced in (PSI). Events with an average of at least 10 junction reads in each condition and a mean PSI between 0.01 and 0.99 in both regions were retained.

Four comparisons matched the pairwise contrasts used for gene expression, and a fifth compared all BAC-72Q with all WT samples. Events were considered differentially spliced at FDR ≤ 0.05 and |ΔPSI| ≥ 0.1. GO Biological Process enrichment was tested with clusterProfiler (v4.12.6), using genes tested by both rMATS and DEXSeq as background, and terms at FDR < 0.25 were considered exploratory.

### Differential exon usage analysis

Reads were counted over a flattened Ensembl release 105 annotations with featureCounts (Rsubread) and tested with DEXSeq (v1.50.0) likelihood ratio tests. Exon bins with fewer than 10 reads in at least 2 samples of every group compared were removed. Regional comparisons were fit within each genotype with mouse as a blocking term (∼ sample + exon + mouse:exon + region:exon), and genotype comparisons within each region included sex (∼ sample + exon + sex:exon + genotype:exon). The genotype by region interaction was tested on all 16 samples by adding a term for BAC-72Q posterior samples to the regional model. Bins with a mean normalized count below 10 were then removed before FDR and per-gene q values were recomputed. Exon bins were considered differentially used at FDR < 0.05 and |Log2 fold change| ≥ 0.25, and genes at q < 0.05.

## QUANTIFICATION AND STATISTICAL ANALYSIS

Statistical analyses were performed in R (v4.4.0). n represents individual mice, with 4 BAC-72Q and 4 WT mice (2 female and 2 male per genotype) and both regions sampled from each mouse. P values were corrected with the Benjamini-Hochberg method unless otherwise stated. Overlap between gene lists was tested with Fisher’s exact test, the balance of lost and gained splicing events with a binomial test, and intron retention with Welch’s t test. Data are shown as mean ± SEM unless otherwise stated. The statistical test, n and significance threshold for each panel are given in the figure legends. R code for figure generation, troubleshooting and documentation was written with the assistance of Claude (Anthropic) and was reviewed, run and validated by the authors on the study data.

## Notes

### Competing Interest Statement

B.L.D is a founder and has sponsored research from Latus Bio, and is on the SAB for Siren Bio. All other authors declare no conflicts of interest.

## REFERENCES

1 Deleanu, R. Challenges in Polyglutamine Diseases: From Dysfunctional Neuronal Circuitries to Neuron-Specific CAG Repeat Instability. Int J Mol Sci 26 (2025). 10.3390/ijms26199755

2 Nobrega, C. et al. Molecular hallmarks of neurodegeneration in polyglutamine spinocerebellar ataxias. Cell Death Dis 16, 826 (2025). 10.1038/s41419-025-08154-2

3 Seidel, K. et al. Brain pathology of spinocerebellar ataxias. Acta Neuropathol 124, 1–21 (2012). 10.1007/s00401-012-1000-x

4 Kampmann, M. Molecular and cellular mechanisms of selective vulnerability in neurodegenerative diseases. Nat Rev Neurosci 25, 351–371 (2024). 10.1038/s41583-024-00806-0

5 Hatten, M. E. & Heintz, N. Mechanisms of neural patterning and specification in the developing cerebellum. Annu Rev Neurosci 18, 385–408 (1995). 10.1146/annurev.ne.18.030195.002125

6 Rub, U. et al. Clinical features, neurogenetics and neuropathology of the polyglutamine spinocerebellar ataxias type 1, 2, 3, 6 and 7. Prog Neurobiol 104, 38–66 (2013). 10.1016/j.pneurobio.2013.01.001

7 Koeppen, A. H. The pathogenesis of spinocerebellar ataxia. Cerebellum 4, 62–73 (2005). 10.1080/14734220510007950

8 Apps, R. & Hawkes, R. Cerebellar cortical organization: a one-map hypothesis. Nat Rev Neurosci 10, 670–681 (2009). 10.1038/nrn2698

9 Kozareva, V. et al. A transcriptomic atlas of mouse cerebellar cortex comprehensively defines cell types. Nature 598, 214–219 (2021). 10.1038/s41586-021-03220-z

10 Zhou, H. et al. Cerebellar modules operate at different frequencies. Elife 3, e02536 (2014). 10.7554/eLife.02536

11 Beekhof, G. C. et al. Activity of Cerebellar Nuclei Neurons Correlates with ZebrinII Identity of Their Purkinje Cell Afferents. Cells 10 (2021). 10.3390/cells10102686

12 Ebner, T. J., Wang, X., Gao, W., Cramer, S. W. & Chen, G. Parasagittal zones in the cerebellar cortex differ in excitability, information processing, and synaptic plasticity. Cerebellum 11, 418–419 (2012). 10.1007/s12311-011-0347-1

13 Yoneshige, A., Suzuki, K., Suzuki, K. & Matsuda, J. A mutation in the saposin C domain of the sphingolipid activator protein (Prosaposin) gene causes neurodegenerative disease in mice. J Neurosci Res 88, 2118–2134 (2010). 10.1002/jnr.22371

14 Tolbert, D. L., Ewald, M., Gutting, J. & La Regina, M. C. Spatial and temporal pattern of Purkinje cell degeneration in shaker mutant rats with hereditary cerebellar ataxia. J Comp Neurol 355, 490–507 (1995). 10.1002/cne.903550403

15 Sarna, J. R. & Hawkes, R. Patterned Purkinje cell death in the cerebellum. Progress in Neurobiology 70, 473–507 (2003). 10.1016/s0301-0082(03)00114-x

16 Martin, K. B. et al. Identification of Novel Pathways Associated with Patterned Cerebellar Purkinje Neuron Degeneration in Niemann-Pick Disease, Type C1. Int J Mol Sci 21 (2019). 10.3390/ijms21010292

17 Kume, A., Takahashi, A., Hashizume, Y. & Asai, J. A histometrical and comparative study on Purkinje cell loss and olivary nucleus cell loss in multiple system atrophy. J Neurol Sci 101, 178–186 (1991). 10.1016/0022-510x(91)90043-7

18 Heckroth, J. A. & Abbott, L. C. Purkinje cell loss from alternating sagittal zones in the cerebellum of leaner mutant mice. Brain Res 658, 93–104 (1994). 10.1016/s0006-8993(09)90014-2

19 Chung, C. et al. Heat Shock Protein Beta-1 Modifies Anterior to Posterior Purkinje Cell Vulnerability in a Mouse Model of Niemann-Pick Type C Disease. PLoS Genet 12, e1006042 (2016). 10.1371/journal.pgen.1006042

20 Biran, V. et al. Cerebellar abnormalities following hypoxia alone compared to hypoxic-ischemic forebrain injury in the developing rat brain. Neurobiol Dis 41, 138–146 (2011). 10.1016/j.nbd.2010.09.001

21 Andersen, B. B., Gundersen, H. J. & Pakkenberg, B. Aging of the human cerebellum: a stereological study. J Comp Neurol 466, 356–365 (2003). 10.1002/cne.10884

22 Donofrio, S. G. et al. Cerebellar Purkinje cell stripe patterns reveal a differential vulnerability and resistance to cell loss during normal aging in mice. Elife 14 (2025). 10.7554/eLife.106273

23 Bartelt, L. C. et al. Dysregulation of zebrin-II cell subtypes in the cerebellum is a shared feature across polyglutamine ataxia mouse models and patients. Sci Transl Med 16, eadn5449 (2024). 10.1126/scitranslmed.adn5449

24 Hamel, K. et al. Cerebellar Heterogeneity and Selective vulnerability in Spinocerebellar Ataxia Type 1 (SCA1). Neurobiol Dis 197, 106530 (2024). 10.1016/j.nbd.2024.106530

25 Nigri, A. et al. Spinocerebellar Ataxia Type 1: One-Year Longitudinal Study to Identify Clinical and MRI Measures of Disease Progression in Patients and Presymptomatic Carriers. Cerebellum 21, 133–144 (2022). 10.1007/s12311-021-01285-0

26 Reetz, K. et al. Genotype-specific patterns of atrophy progression are more sensitive than clinical decline in SCA1, SCA3 and SCA6. Brain 136, 905–917 (2013). 10.1093/brain/aws369

27 Hernandez-Castillo, C. R., King, M., Diedrichsen, J. & Fernandez-Ruiz, J. Unique degeneration signatures in the cerebellar cortex for spinocerebellar ataxias 2, 3, and 7. Neuroimage Clin 20, 931–938 (2018). 10.1016/j.nicl.2018.09.026

28 Jacobi, H. et al. The natural history of spinocerebellar ataxia type 1, 2, 3, and 6: a 2-year follow-up study. Neurology 77, 1035–1041 (2011). 10.1212/WNL.0b013e31822e7ca0

29 Estrada, R., Galarraga, J., Orozco, G., Nodarse, A. & Auburger, G. Spinocerebellar ataxia 2 (SCA2): morphometric analyses in 11 autopsies. Acta Neuropathol 97, 306–310 (1999). 10.1007/s004010050989

30 Burk, K. et al. Autosomal dominant cerebellar ataxia type I clinical features and MRI in families with SCA1, SCA2 and SCA3. Brain 119 ( Pt 5), 1497–1505 (1996). 10.1093/brain/119.5.1497

31 Jung, B. C. et al. MRI shows a region-specific pattern of atrophy in spinocerebellar ataxia type 2. Cerebellum 11, 272–279 (2012). 10.1007/s12311-011-0308-8

32 Robertson, J. W. et al. The Pattern and Stages of Atrophy in Spinocerebellar Ataxia Type 2: Volumetrics from ENIGMA-Ataxia. Mov Disord 40, 651–661 (2025). 10.1002/mds.30143

33 Yokoshi, M. et al. Direct binding of Ataxin-2 to distinct elements in 3’ UTRs promotes mRNA stability and protein expression. Mol Cell 55, 186–198 (2014). 10.1016/j.molcel.2014.05.022

34 Satterfield, T. F. & Pallanck, L. J. Ataxin-2 and its Drosophila homolog, ATX2, physically assemble with polyribosomes. Hum Mol Genet 15, 2523–2532 (2006). 10.1093/hmg/ddl173

35 Nonhoff, U. et al. Ataxin-2 interacts with the DEAD/H-box RNA helicase DDX6 and interferes with P-bodies and stress granules. Mol Biol Cell 18, 1385–1396 (2007). 10.1091/mbc.e06-12-1120

36 Elden, A. C. et al. Ataxin-2 intermediate-length polyglutamine expansions are associated with increased risk for ALS. Nature 466, 1069–1075 (2010). 10.1038/nature09320

37 Costa, R. G., Conceicao, A., Matos, C. A. & Nobrega, C. The polyglutamine protein ATXN2: from its molecular functions to its involvement in disease. Cell Death Dis 15, 415 (2024). 10.1038/s41419-024-06812-5

38 Dansithong, W. et al. Ataxin-2 regulates RGS8 translation in a new BAC-SCA2 transgenic mouse model. PLoS Genet 11, e1005182 (2015). 10.1371/journal.pgen.1005182

39 Moakley, D. F. et al. Reverse engineering neuron-type-specific and type-orthogonal splicing-regulatory networks using diverse cellular transcriptomes. Cell Rep 44, 115898 (2025). 10.1016/j.celrep.2025.115898

40 Furlanis, E., Traunmuller, L., Fucile, G. & Scheiffele, P. Landscape of ribosome-engaged transcript isoforms reveals extensive neuronal-cell-class-specific alternative splicing programs. Nat Neurosci 22, 1709–1717 (2019). 10.1038/s41593-019-0465-5

41 Shibata, H., Huynh, D. P. & Pulst, S. M. A novel protein with RNA-binding motifs interacts with ataxin-2. Hum Mol Genet 9, 1303–1313 (2000). 10.1093/hmg/9.9.1303

42 Gehman, L. T. et al. The splicing regulator Rbfox1 (A2BP1) controls neuronal excitation in the mammalian brain. Nat Genet 43, 706–711 (2011). 10.1038/ng.841

43 Shorrock, H. K. et al. Widespread alternative splicing dysregulation occurs presymptomatically in CAG expansion spinocerebellar ataxias. Brain 147, 486–504 (2024). 10.1093/brain/awad329

44 Olmos, V. et al. Dysregulation of alternative splicing in spinocerebellar ataxia type 1. Hum Mol Genet 33, 138–149 (2024). 10.1093/hmg/ddad170

45 Yamagishi, R. et al. Concerted action of ataxin-2 and PABPC1-bound mRNA poly(A) tail in the formation of stress granules. Nucleic Acids Res 52, 9193–9209 (2024). 10.1093/nar/gkae497

46 Le, N. et al. Nab proteins are essential for peripheral nervous system myelination. Nat Neurosci 8, 932–940 (2005). 10.1038/nn1490

47 Pekhletski, R. et al. Impaired cerebellar synaptic plasticity and motor performance in mice lacking the mGluR4 subtype of metabotropic glutamate receptor. J Neurosci 16, 6364–6373 (1996). 10.1523/JNEUROSCI.16-20-06364.1996

48 <Chung et al. - 2016 - Heat Shock Protein Beta-1 Modifies Anterior to Posterior Purkinje Cell Vulnerability in a Mouse Model of Nieman(2).pdf>.

49 Stetler, R. A. et al. Phosphorylation of HSP27 by protein kinase D is essential for mediating neuroprotection against ischemic neuronal injury. J Neurosci 32, 2667–2682 (2012). 10.1523/JNEUROSCI.5169-11.2012

50 Ingram, M. et al. Cerebellar Transcriptome Profiles of ATXN1 Transgenic Mice Reveal SCA1 Disease Progression and Protection Pathways. Neuron 89, 1194–1207 (2016). 10.1016/j.neuron.2016.02.011

51 Mehmood, A. et al. Systematic evaluation of differential splicing tools for RNA-seq studies. Brief Bioinform 21, 2052–2065 (2020). 10.1093/bib/bbz126

52 Aquino, J. et al. A novel splicing graph allows a direct comparison between exon-based and splice junction-based approaches to alternative splicing detection. Brief Bioinform 26 (2025). 10.1093/bib/bbaf204

53 Liu, Y. et al. A case report of spinocerebellar ataxia with TRPC3 gene mutation and review of literature. J Hum Genet 71, 369–372 (2026). 10.1038/s10038-025-01449-4

54 Klockgether, T., Mariotti, C. & Paulson, H. L. Spinocerebellar ataxia. Nat Rev Dis Primers 5, 24 (2019). 10.1038/s41572-019-0074-3

55 Ernst, W. L. & Noebels, J. L. Expanded alternative splice isoform profiling of the mouse Cav3.1/alpha1G T-type calcium channel. BMC Mol Biol 10, 53 (2009). 10.1186/1471-2199-10-53

56 Cederholm, J. M. E., Kim, Y., von Jonquieres, G. & Housley, G. D. Human Brain Region-Specific Alternative Splicing of TRPC3, the Type 3 Canonical Transient Receptor Potential Non-Selective Cation Channel. Cerebellum 18, 536–543 (2019). 10.1007/s12311-019-01026-4

57 Kim, Y. et al. Alternative splicing of the TRPC3 ion channel calmodulin/IP3 receptor-binding domain in the hindbrain enhances cation flux. J Neurosci 32, 11414–11423 (2012). 10.1523/JNEUROSCI.6446-11.2012

58 Wu, B. et al. TRPC3 is a major contributor to functional heterogeneity of cerebellar Purkinje cells. Elife 8 (2019). 10.7554/eLife.45590

59 Long, C. et al. Ataxia and Purkinje cell degeneration in mice lacking the CAMTA1 transcription factor. Proc Natl Acad Sci U S A 111, 11521–11526 (2014). 10.1073/pnas.1411251111

60 Thevenon, J. et al. Intragenic CAMTA1 rearrangements cause non-progressive congenital ataxia with or without intellectual disability. J Med Genet 49, 400–408 (2012). 10.1136/jmedgenet-2012-100856

61 Aliyeva, A., Lennon, C. D., Cleary, J. D., Shorrock, H. K. & Berglund, J. A. Dysregulation of alternative splicing is a transcriptomic feature of patient-derived fibroblasts from CAG repeat expansion spinocerebellar ataxias. Hum Mol Genet 34, 239–250 (2025). 10.1093/hmg/ddae174

62 Tu, J. C. et al. Homer binds a novel proline-rich motif and links group 1 metabotropic glutamate receptors with IP3 receptors. Neuron 21, 717–726 (1998). 10.1016/s0896-6273(00)80589-9

63 Houlden, H. et al. Mutations in TTBK2, encoding a kinase implicated in tau phosphorylation, segregate with spinocerebellar ataxia type 11. Nat Genet 39, 1434–1436 (2007). 10.1038/ng.2007.43

64 Kalume, F., Yu, F. H., Westenbroek, R. E., Scheuer, T. & Catterall, W. A. Reduced sodium current in Purkinje neurons from Nav1.1 mutant mice: implications for ataxia in severe myoclonic epilepsy in infancy. J Neurosci 27, 11065–11074 (2007). 10.1523/JNEUROSCI.2162-07.2007

65 Kashiwabuchi, N. et al. Impairment of motor coordination, Purkinje cell synapse formation, and cerebellar long-term depression in GluR delta 2 mutant mice. Cell 81, 245–252 (1995). 10.1016/0092-8674(95)90334-8

66 Matsushima, A. et al. Transcriptional vulnerabilities of striatal neurons in human and rodent models of Huntington’s disease. Nat Commun 14, 282 (2023). 10.1038/s41467-022-35752-x

67 Matlik, K. et al. Cell-type-specific CAG repeat expansions and toxicity of mutant Huntingtin in human striatum and cerebellum. Nat Genet 56, 383–394 (2024). 10.1038/s41588-024-01653-6

68 Pressl, C. et al. Selective Vulnerability of Layer 5a Corticostriatal Neurons in Huntington’s Disease. bioRxiv (2023). 10.1101/2023.04.24.538096

69 Handsaker, R. E. et al. Long somatic DNA-repeat expansion drives neurodegeneration in Huntington’s disease. Cell 188, 623–639 e619 (2025). 10.1016/j.cell.2024.11.038

70 Rosas, H. D. et al. Complexity and heterogeneity: what drives the ever-changing brain in Huntington’s disease? Ann N Y Acad Sci 1147, 196–205 (2008). 10.1196/annals.1427.034

71 Baffuto, M. et al. Epigenetic mechanisms governing cell type specific somatic expansion and toxicity in Huntington’s disease. bioRxiv (2025). 10.1101/2025.05.21.653721

72 Brule, B. et al. Accelerated epigenetic aging in Huntington’s disease involves polycomb repressive complex 1. Nat Commun 16, 1550 (2025). 10.1038/s41467-025-56722-z

73 Becht, E. et al. Estimating the population abundance of tissue-infiltrating immune and stromal cell populations using gene expression. Genome Biol 17, 218 (2016). 10.1186/s13059-016-1070-5

74 Mancarci, B. O. et al. Cross-Laboratory Analysis of Brain Cell Type Transcriptomes with Applications to Interpretation of Bulk Tissue Data. eNeuro 4 (2017). 10.1523/ENEURO.0212-17.2017

