## Supplemental Figures for "Pathogenic CAG repeat expansion in ataxin-2 disrupts region-specific gene expression and RNA splicing"

### SUPPLEMENTAL MATERIALS

#### Figure S1

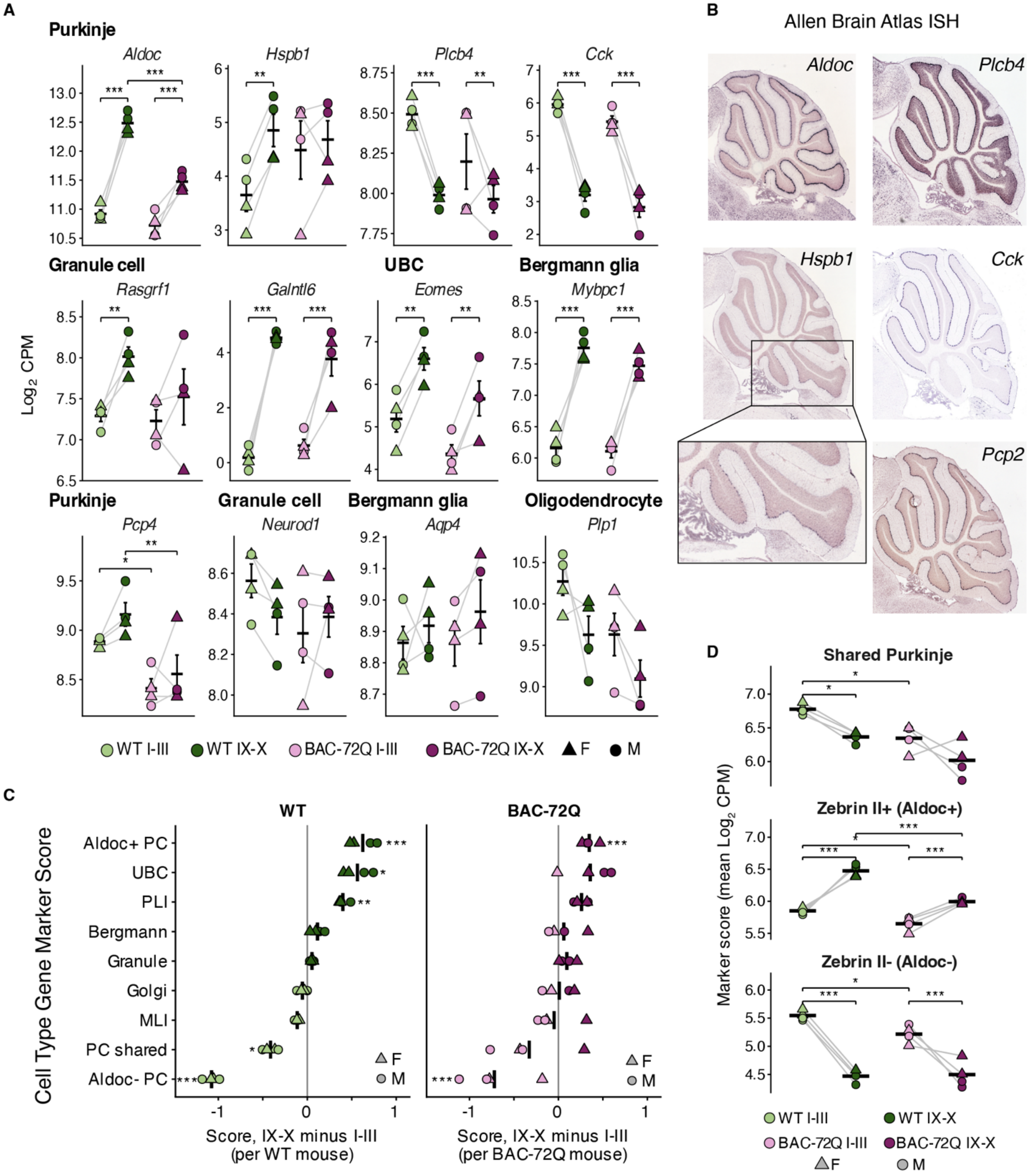

**Figure S1. Validation of regional microdissection and cell type marker expression, related to Figure 1.**

**(A)** Expression of established regional markers for Purkinje cells (*Aldoc*, *Hspb1*, *Plcb4* and *Cck*), granule cells (*Rasgrf1*, *Galntl6*), unipolar brush cells (*Eomes)* and Bergmann glia (*Mybpc1*). The bottom row shows broadly expressed markers of Purkinje cells (*Pcp4*), granule cells (*Neurod1*), Bergmann glia (*Aqp4*) and oligodendrocytes (*Plp1*) that did not vary by region in either genotype. Each point represents one sample, with lines connecting regions from the same mouse. Bars show mean ± SEM.

**(B)** In situ hybridization of *Aldoc*, *Plcb4, Hspb1, Cck,* and *Pcp2* in sagittal sections of the adult mouse cerebellum, with lobules I-III and IX-X indicated. Image credit: Allen Institute for Brain Science, Allen Mouse Brain Atlas[1], mouse.brain-map.org.

**(C)** Regional difference in cell type marker scores (IX-X minus I-III) in WT (left) and BAC-72Q (right) mice. Scores are the mean $Log_2$ CPM of the top 50 unique markers per cell type from a single-cell cerebellar atlas[2]. Each point is one mouse. Color, region with the higher score. Black ticks, mean.

**(D)** Scores for markers shared by all Purkinje cells or specific to Aldoc-positive or Aldoc-negative Purkinje cells. Lines connect the two regions of each mouse. Bars, mean.

N = 4 mice per genotype (2M/2F). Significance from limma-voom models with mouse as a blocking factor, adjusted for sex, with Benjamini-Hochberg correction. *FDR < 0.05, **FDR < 0.01, ***FDR < 0.001. PC, Purkinje cell. UBC, unipolar brush cell. PLI, Purkinje layer interneuron. MLI, molecular layer interneuron.

See also Table S1.

### Figure S2

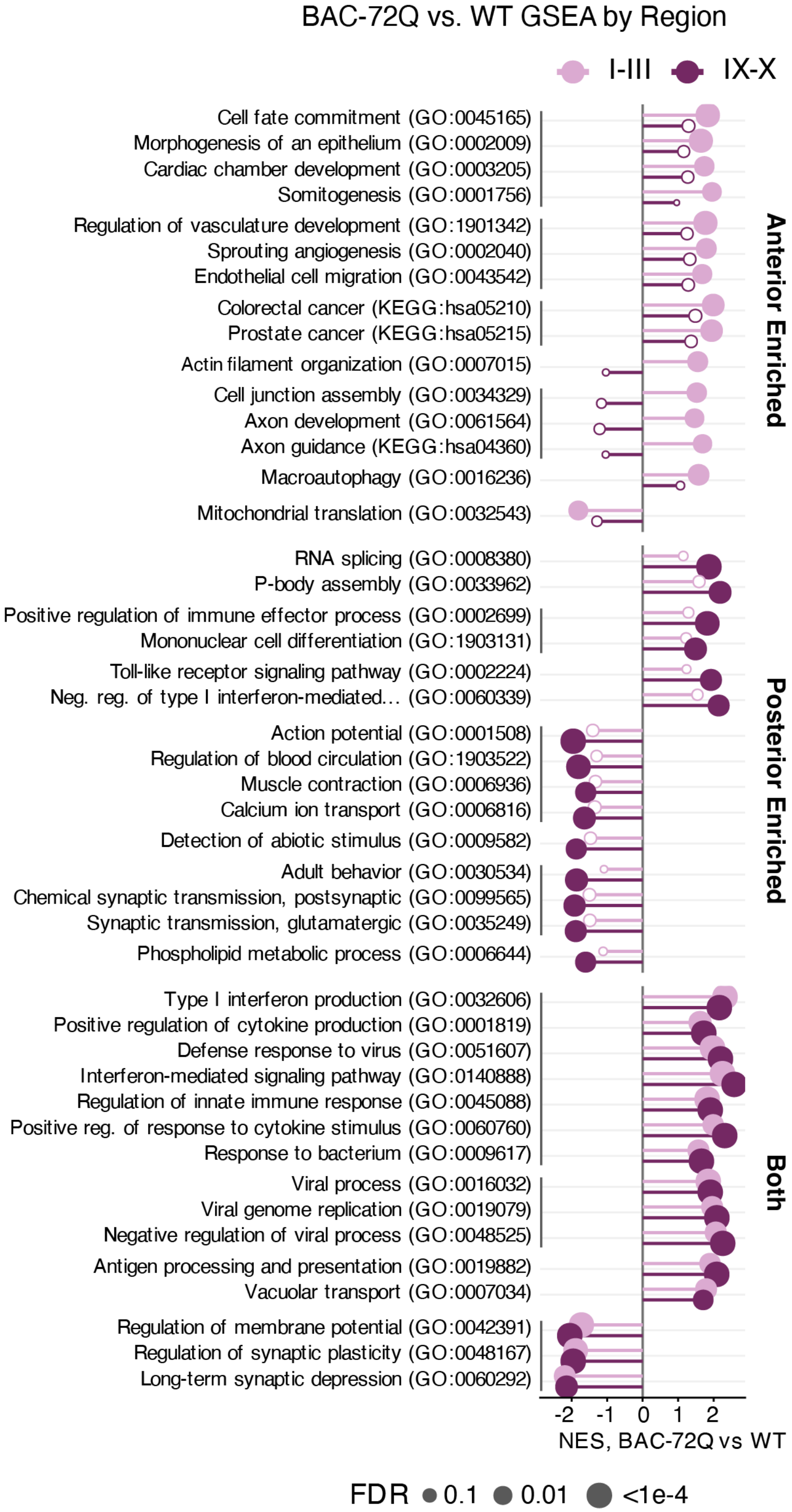


BAC-72Q vs. WT GSEA by Region
I-III
IX-X
Cell fate commitment (GO:0045165)
Morphogenesis of an epithelium (GO:0002009)
Cardiac chamber development (GO:0003205)
Somitogenesis (GO:0001756)
Regulation of vasculature development (GO:1901342)
Sprouting angiogenesis (GO:0002040)
Endothelial cell migration (GO:0043542)
Colorectal cancer (KEGG:hsa05210)
Prostate cancer (KEGG:hsa05215)
Actin filament organization (GO:0007015)
Cell junction assembly (GO:0034329)
Axon development (GO:0061564)
Axon guidance (KEGG:hsa04360)
Macroautophagy (GO:0016236)
Mitochondrial translation (GO:0032543)
Anterior Enriched
RNA splicing (GO:0008380)
P-body assembly (GO:0033962)
Positive regulation of immune effector process (GO:0002699)
Mononuclear cell differentiation (GO:1903131)
Toll-like receptor signaling pathway (GO:0002224)
Neg. reg. of type I interferon-mediated... (GO:0060339)
Action potential (GO:0001508)
Regulation of blood circulation (GO:1903522)
Muscle contraction (GO:0006936)
Calcium ion transport (GO:0006816)
Detection of abiotic stimulus (GO:0009582)
Adult behavior (GO:0030534)
Chemical synaptic transmission, postsynaptic (GO:0099565)
Synaptic transmission, glutamatergic (GO:0035249)
Phospholipid metabolic process (GO:0006644)
Posterior Enriched
Type I interferon production (GO:0032606)
Positive regulation of cytokine production (GO:0001819)
Defense response to virus (GO:0051607)
Interferon-mediated signaling pathway (GO:0140888)
Regulation of innate immune response (GO:0045088)
Positive reg. of response to cytokine stimulus (GO:0060760)
Response to bacterium (GO:0009617)
Viral process (GO:0016032)
Viral genome replication (GO:0019079)
Negative regulation of viral process (GO:0048525)
Antigen processing and presentation (GO:0019882)
Vacuolar transport (GO:0007034)
Regulation of membrane potential (GO:0042391)
Regulation of synaptic plasticity (GO:0048167)
Long-term synaptic depression (GO:0060292)
Both
-2 -1 0 1 2
NES, BAC-72Q vs WT
FDR 0.1 0.01 <1e-4

**Figure S2. Region-specific and shared pathway changes in BAC-72Q mice, related to Figure 2**

GSEA of GO and KEGG gene sets for BAC-72Q vs. WT, performed separately in lobules I-III and IX-X. Gene sets are grouped by whether they were significant (FDR $< 0.05$) only in I-III (Anterior Enriched), only in IX-X (Posterior Enriched), or in both regions in the same direction (Both). The top 15 nonredundant gene sets per group are shown, ranked by FDR, Line length, normalized enrichment score (NES), with positive values indicating higher expression in BAC-72Q. Dot size, FDR. Filled dots, FDR $< 0.05$. Open dots, FDR $\geq 0.05$. Vertical bars, clusters of gene sets with overlapping genes.

See also Table S2.

### Figure S3

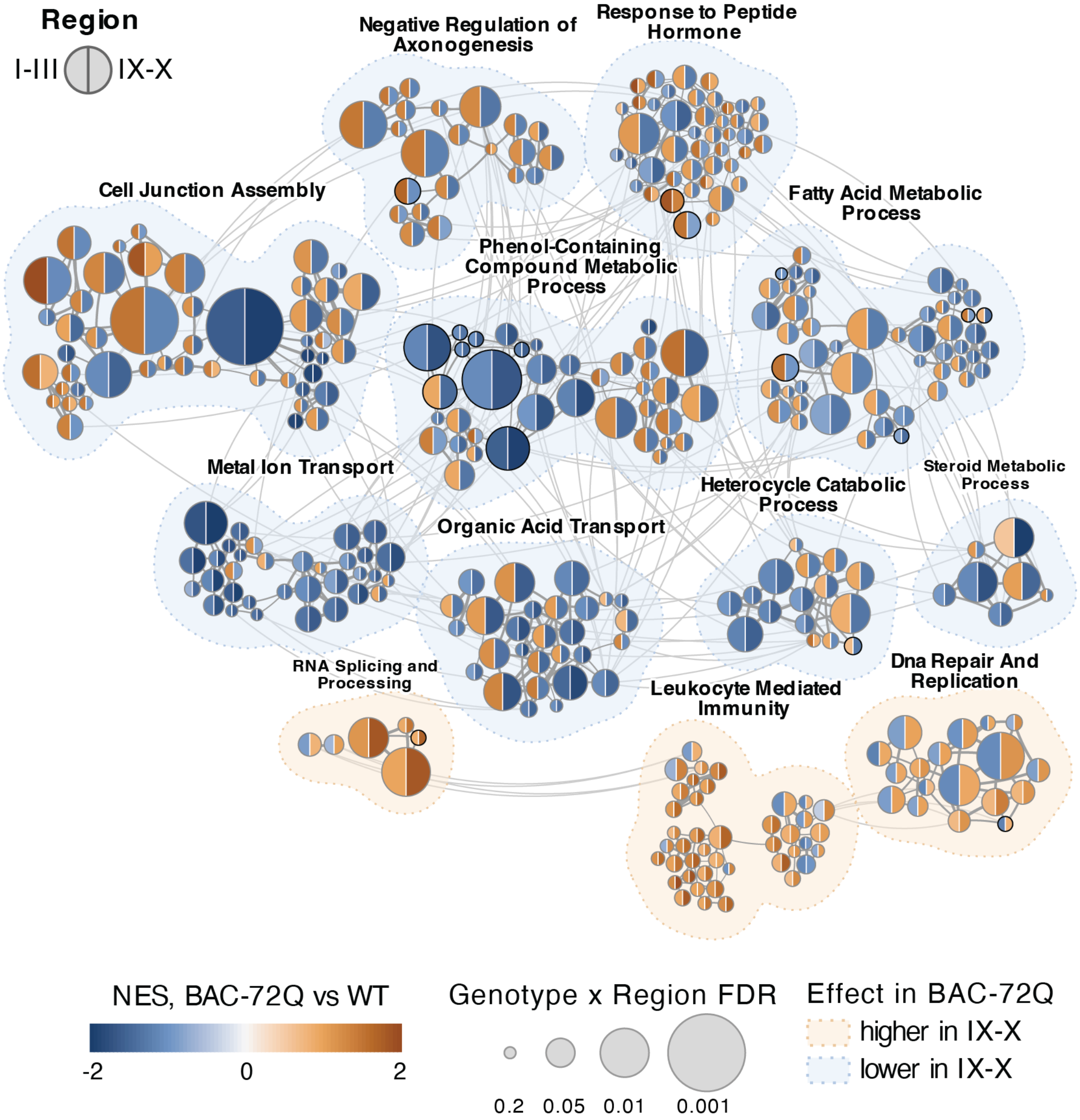

Region
I-III
IX-X
Negative Regulation of Axonogenesis
Response to Peptide Hormone
Cell Junction Assembly
Fatty Acid Metabolic Process
Phenol-Containing Compound Metabolic Process
Metal Ion Transport
Steroid Metabolic Process
Heterocycle Catabolic Process
Organic Acid Transport
RNA Splicing and Processing
Dna Repair And Replication
Leukocyte Mediated Immunity
NES, BAC-72Q vs WT
-2 0 2
Genotype x Region FDR
0.2 0.05 0.01 0.001
Effect in BAC-72Q
higher in IX-X
lower in IX-X

**Figure S3. Network of pathways with region-dependent responses to mutant ATXN2, related to Figure 2**

GO and KEGG gene sets with a genotype by region interaction. Each node represents a gene set, with color showing the NES for BAC-72Q vs. WT in lobules I-III (left) and IX-X (right). Node size, interaction FDR. Black outlines, KEGG gene sets. Lines connect gene sets that share leading edge genes. Gene sets were clustered into themes by shared leading edge genes and named by a representative GO term. Shading, themes in which the effect of BAC-72Q was higher or lower in IX-X than in I-III. Node position approximates similarity.

See also Table S2.

### Figure S4

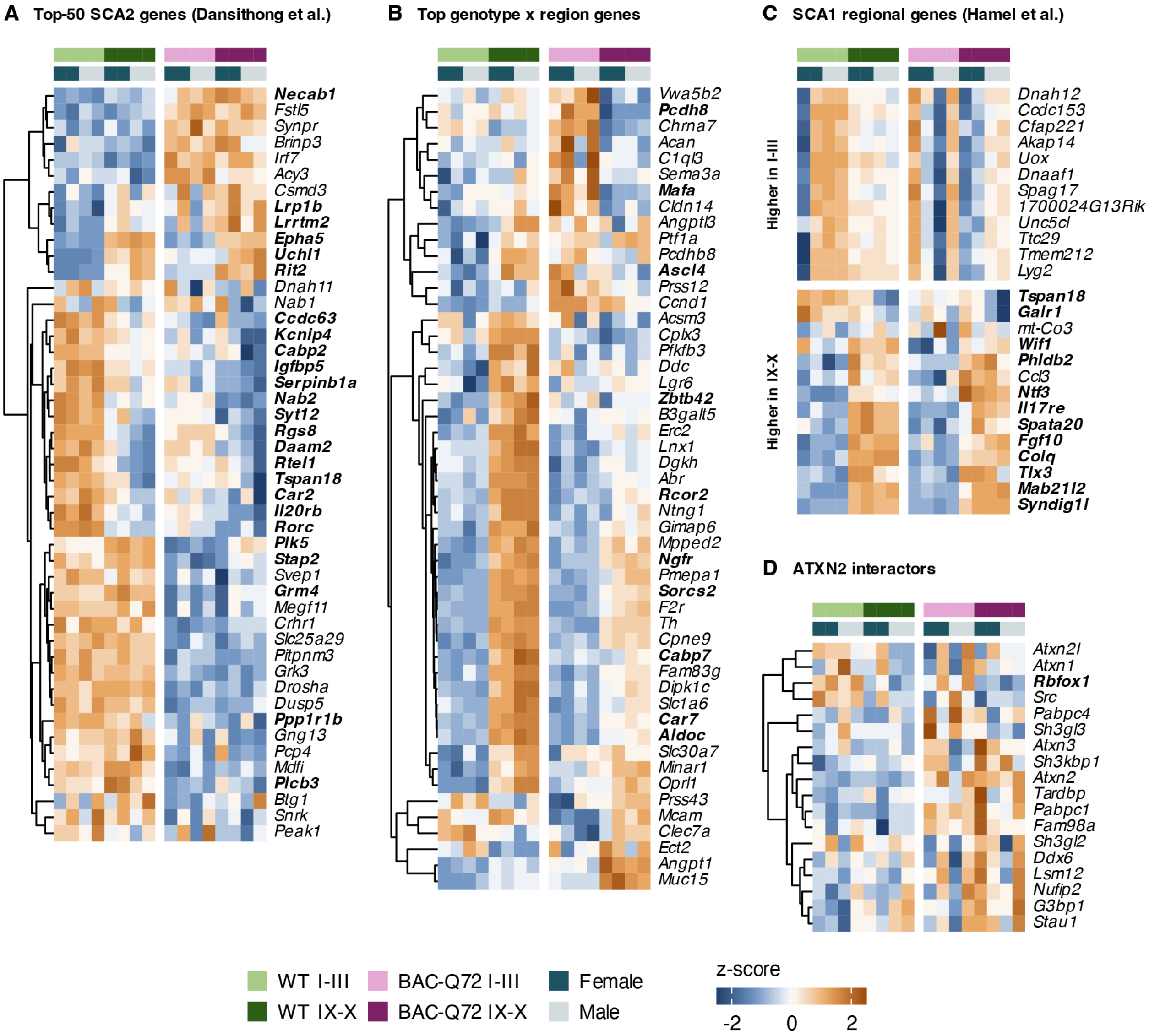


**A** **Top-50 SCA2 genes (Dansithong et al.)**
***Necab1***
*Fstl5*
*Synpr*
*Brinp3*
*Irf7*
*Acy3*
*Csmd3*
***Lrp1b***
***Lrrtm2***
***Epha5***
***Uchl1***
***Rit2***
*Dnah11*
*Nab1*
***Ccdc63***
***Kcnip4***
***Cabp2***
***Igfbp5***
***Serpinb1a***
***Nab2***
***Syt12***
***Rgs8***
***Daam2***
***Rtel1***
***Tspan18***
***Car2***
***Il20rb***
***Rorc***
***Plk5***
***Stap2***
*Svep1*
***Grm4***
*Megf11*
*Crhr1*
*Slc25a29*
*Pitpnm3*
*Grk3*
*Drosha*
*Dusp5*
***Ppp1r1b***
*Gng13*
*Pcp4*
*Mdfi*
***Plcb3***
*Btg1*
*Snrk*
*Peak1*

**B** **Top genotype x region genes**
*Vwa5b2*
***Pcdh8***
*Chrna7*
*Acan*
*C1ql3*
*Sema3a*
***Mafa***
*Cldn14*
*Angptl3*
*Ptf1a*
*Pcdhb8*
***Ascl4***
*Prss12*
*Ccnd1*
*Acsm3*
*Cplx3*
*Pfkfb3*
*Ddc*
*Lgr6*
***Zbtb42***
*B3galt5*
*Erc2*
*Lnx1*
*Dgkh*
*Abr*
***Rcor2***
*Ntng1*
*Gimap6*
*Mpped2*
***Ngfr***
*Pmepa1*
***Sorcs2***
*F2r*
*Th*
*Cpne9*
***Cabp7***
*Fam83g*
*Dipk1c*
*Slc1a6*
***Car7***
***Aldoc***
*Slc30a7*
*Minar1*
*Oprl1*
*Prss43*
*Mcam*
*Clec7a*
*Ect2*
*Angpt1*
*Muc15*

**C** **SCA1 regional genes (Hamel et al.)**
**Higher in I-III**
*Dnah12*
*Ccdc153*
*Cfap221*
*Akap14*
*Uox*
*Dnaaf1*
*Spag17*
*1700024G13Rik*
*Unc5cl*
*Ttc29*
*Tmem212*
*Lyg2*
**Higher in IX-X**
***Tspan18***
***Galr1***
*mt-Co3*
***Wif1***
***Phldb2***
*Ccl3*
***Ntf3***
***Il17re***
***Spata20***
***Fgf10***
***Colq***
***Tlx3***
***Mab21l2***
***Syndig1l***

**D** **ATXN2 interactors**
*Atxn2l*
*Atxn1*
***Rbfox1***
*Src*
*Pabpc4*
*Sh3gl3*
*Atxn3*
*Sh3kbp1*
*Atxn2*
*Tardbp*
*Pabpc1*
*Fam98a*
*Sh3gl2*
*Ddx6*
*Lsm12*
*Nufip2*
*G3bp1*
*Stau1*

WT I-III
WT IX-X
BAC-Q72 I-III
BAC-Q72 IX-X
Female
Male
z-score
-2
0
2

**Figure S4. Heatmaps of expression of SCA2, SCA1, ATXN2 interactor gene signatures, and genotype x region genes, related to Figure 2**

**(A)** Expression of protein-coding genes among the top 50 genes previously reported to change in the BAC-72Q cerebellum[3], hierarchically clustered. (n = 47 identified in dataset). Bolded genes are differentially expressed between lobules I-III and IX-X in the WT cerebellum (FDR < 0.05, $|Log_2$ FC ≥ 0.25).

**(B)** Expression of the top 50 genes ranked by genotype x region interaction P value, hierarchically clustered. Bolded genes are significant by genotype x region interaction analysis (FDR < 0.1).

**(C)** Expression of genes reported to differ between cerebellar regions in SCA1 knock in mice[4] ($Atxn1^{154Q/2Q}$), grouped by the region of higher expression in Hamel et al. Bolded genes are differentially expressed between lobules I-III and IX-X in the WT cerebellum (FDR < 0.05, $|Log_2$ FC ≥ 0.25).

**(D)** Expression of known ATXN2 interactors by STRING (string-db.org), hierarchically clustered. Bolded genes are differentially expressed between lobules I-III and IX-X in the WT cerebellum (FDR < 0.05, $|Log_2$ FC ≥ 0.25).

Color, z-score of $Log_2$ CPM for each gene across all 16 samples. Columns are individual samples grouped by genotype and region, with sex indicated.

See also Table S2.

### Figure S5

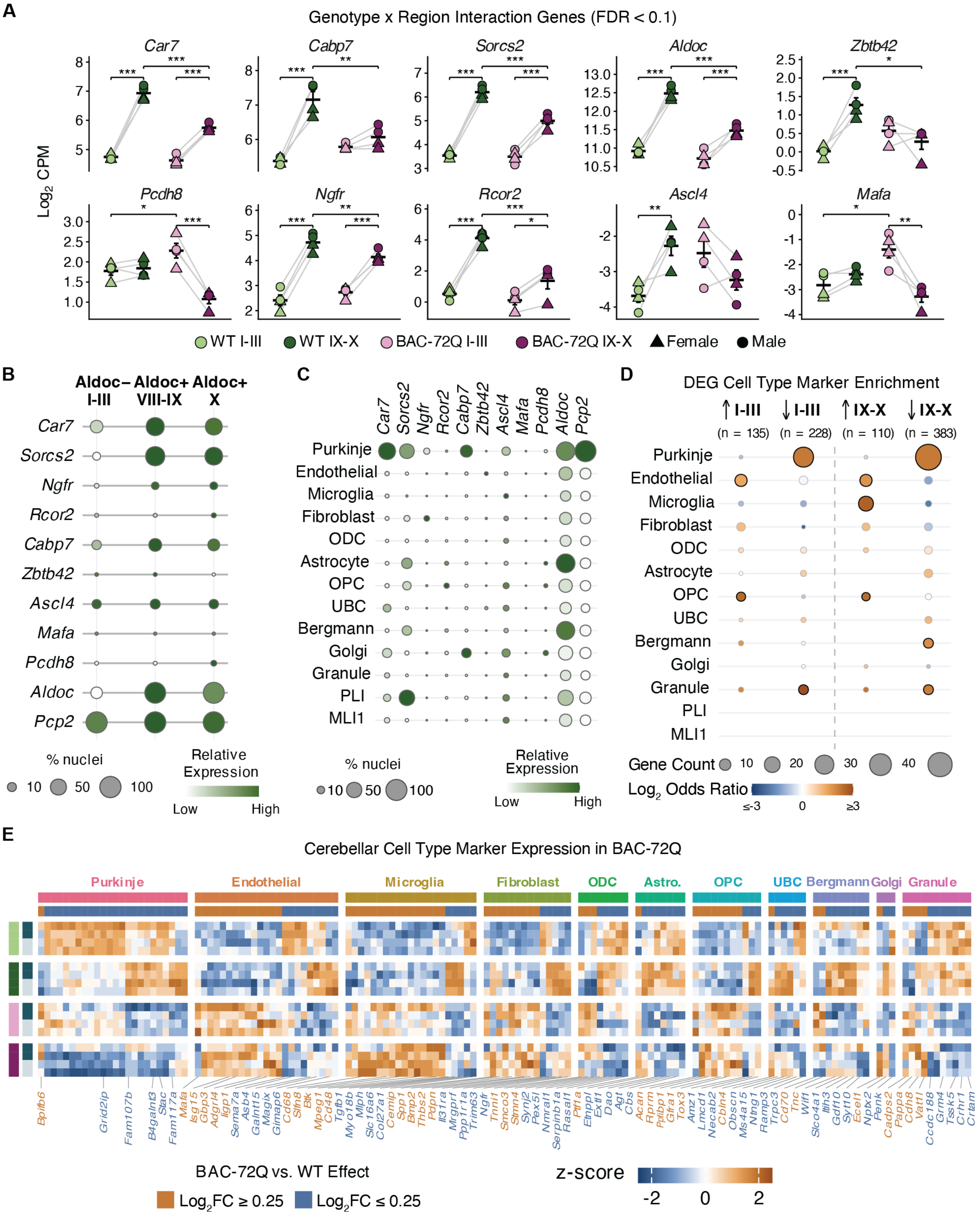

A
Genotype x Region Interaction Genes (FDR < 0.1)
$Log_2$ CPM
Car7
8 7 6 5
*** *** ***
Cabp7
8 7 6
*** **
Sorcs2
7 6 5 4 3
*** *** ***
Aldoc
13.0 12.5 12.0 11.5 11.0 10.5
*** *** ***
Zbtb42
2.5 2.0 1.5 1.0 0.5 0.0 -0.5
*** *
Pcdh8
3.0 2.5 2.0 1.5 1.0
* ***
Ngfr
6 5 4 3 2
*** ** ***
Rcor2
6 4 2 0
*** *** *
Ascl4
-2 -3 -4
**
Mafa
0 -1 -2 -3 -4
* **
WT I-III
WT IX-X
BAC-72Q I-III
BAC-72Q IX-X
Female
Male
B
Aldoc− I-III
Aldoc+ VIII-IX
Aldoc+ X
Car7
Sorcs2
Ngfr
Rcor2
Cabp7
Zbtb42
Ascl4
Mafa
Pcdh8
Aldoc
Pcp2
% nuclei
10 50 100
Relative Expression
Low High
C
Car7
Sorcs2
Ngfr
Rcor2
Cabp7
Zbtb42
Ascl4
Mafa
Pcdh8
Aldoc
Pcp2
Purkinje
Endothelial
Microglia
Fibroblast
ODC
Astrocyte
OPC
UBC
Bergmann
Golgi
Granule
PLI
MLI1
% nuclei
10 50 100
Relative Expression
Low High
D
DEG Cell Type Marker Enrichment
↑ I-III (n = 135)
↓ I-III (n = 228)
↑ IX-X (n = 110)
↓ IX-X (n = 383)
Purkinje
Endothelial
Microglia
Fibroblast
ODC
Astrocyte
OPC
UBC
Bergmann
Golgi
Granule
PLI
MLI1
Gene Count
10 20 30 40
$Log_2$ Odds Ratio
≤-3 0 ≥3
E
Cerebellar Cell Type Marker Expression in BAC-72Q
Purkinje
Endothelial
Microglia
Fibroblast
ODC
Astro.
OPC
UBC
Bergmann
Golgi
Granule
Bpifb6
Grid2ip
Fam107b
B4galnt3
Stac
Fam117a
Mafa
Isg15
Gbp3
Adgrl4
Iigp1
Sema7a
Asb4
Galnt15
Magix
Gimap6
Cd68
Slfn8
Btk
Mpeg1
Cd48
Tgfb1
Myo18b
Mlph
Slc16a6
Col27a1
Cemip
Spp1
Bmp2
Thbs2
Pdpn
Il31ra
Mrgprf
Ppp1r1a
Trim63
Ngfr
Tnni1
Smco3
Stmn4
Synj2
Pex5l
Nmral1
Serpinb1a
Rasal1
Ptf1a
Etnppl
Extl1
Dao
Agt
Cbs
Acan
Rprm
Ppfibp1
Gfra1
Tox3
Amz1
Lmcd1
Necab2
Cbln4
Obscn
Ms4a15
Ntng1
Ramp3
Trpc3
Cd70
Tnc
Wif1
Slco4a1
Itih3
Gdf10
Syt10
Ecel1
Nptx2
Penk
Cadps2
Pappa
Cdh8
Vat1l
Ccdc188
Grm4
Tssk5
Crhr1
Crtam
BAC-72Q vs. WT Effect
$Log_2FC$ ≥ 0.25
$Log_2FC$ ≤ 0.25
z-score
-2 0 2

**Figure S5. Cell type context of genes altered in BAC-72Q mice, related to Figure 2**

**(A)** Expression of the ten genes with a genotype by region interaction (FDR < 0.1). Lines connect the two regions of each mouse. Mean ± SEM. Brackets, limma-voom FDR for differences between regions within each genotype and between genotypes within each region. *FDR < 0.05, **FDR < 0.01, ***FDR < 0.001. n = 4 mice per genotype (2M/2F).

**(B and C)** Expression of the genes in (A) and the pan-Purkinje marker *Pcp2* in Purkinje cell subtypes, labeled by Aldoc status and lobule (B), and in cerebellar cell types (C), from a single-nucleus atlas of the WT mouse cerebellum[2]. Dot size, percentage of nuclei expressing the gene. Color, relative expression scaled per gene.

**(D)** Cell type enrichment of genes increased or decreased in BAC-72Q vs. WT mice in each region (FDR < 0.05, $|Log_2FC| \geq 0.25$). Each gene was assigned to the atlas cell type with its highest expression. n, number of genes tested. Dot size, number of genes assigned to each cell type. Color, Log2 odds ratio. Black outlines, FDR < 0.05 (Fisher's exact test, Benjamini-Hochberg correction).

**(E)** Expression of the differentially expressed genes assigned to each cell type in (D). Columns are genes, grouped by cell type and by direction of change in BAC-72Q. Rows are individual samples, with side bars showing genotype and region and sex. Color, z-score of $Log_2$ CPM. Top genes per cell type are annotated.

ODC, oligodendrocyte. OPC, oligodendrocyte precursor cell. Astro., astrocyte. UBC, unipolar brush cell. PLI, Purkinje layer interneuron. MLI, molecular layer interneuron.

See also Table S2.

### Figure S6

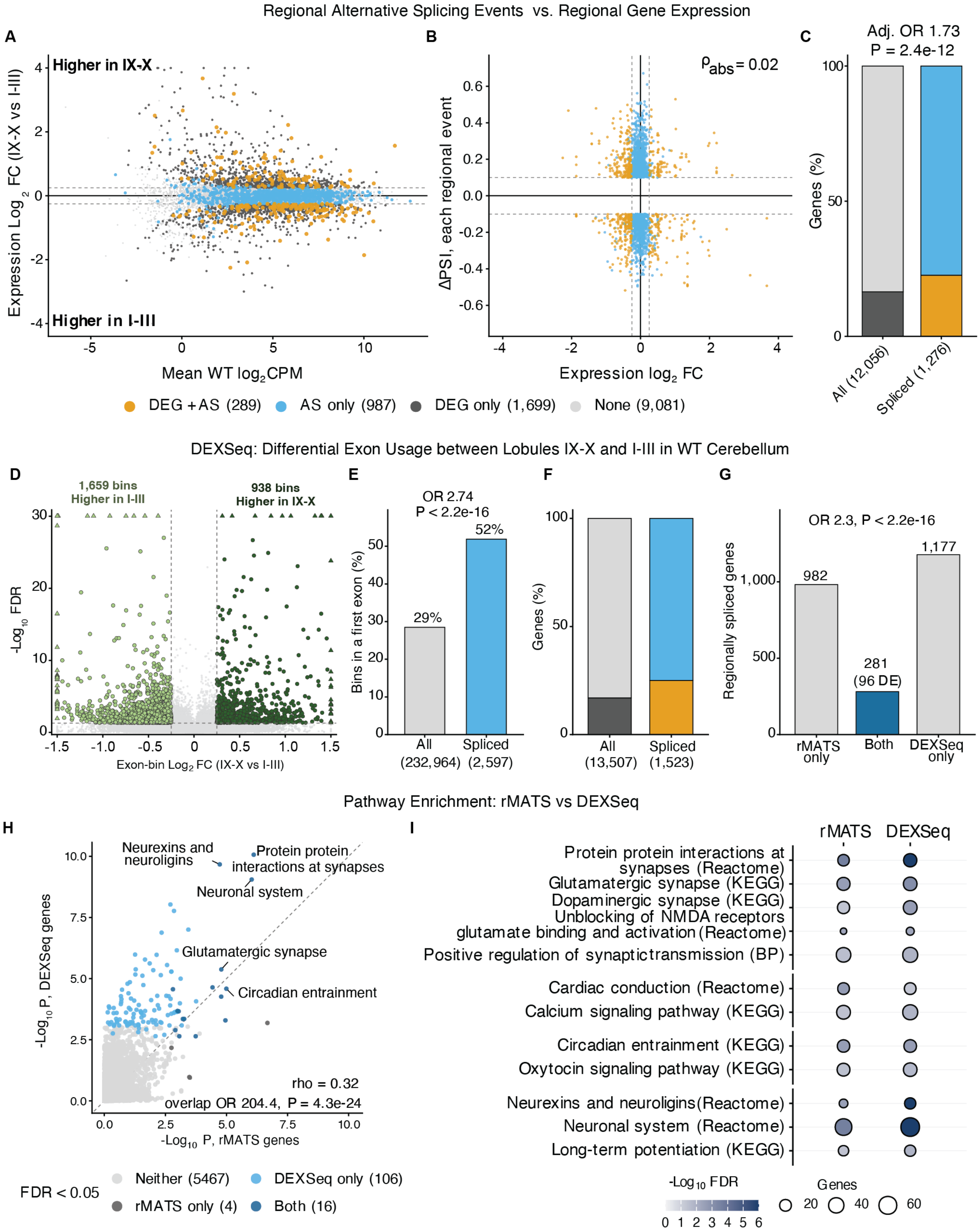


Regional Alternative Splicing Events vs. Regional Gene Expression
A
Higher in IX-X
Higher in I-III
Expression $Log_2$ FC (IX-X vs I-III)
4
2
0
-2
-4
-5
0
5
10
Mean WT $log_2$CPM
B
$\rho_{abs}$ = 0.02
ΔPSI, each regional event
0.6
0.4
0.2
0.0
-0.2
-0.4
-0.6
-4
-2
0
2
4
Expression $log_2$ FC
DEG +AS (289)
AS only (987)
DEG only (1,699)
None (9,081)
C
Adj. OR 1.73
P = 2.4e-12
Genes (%)
100
50
0
All (12,056)
Spliced (1,276)
DEXSeq: Differential Exon Usage between Lobules IX-X and I-III in WT Cerebellum
D
1,659 bins
Higher in I-III
938 bins
Higher in IX-X
-$Log_{10}$ FDR
30
20
10
0
-1.5
-1.0
-0.5
0
0.5
1.0
1.5
Exon-bin $Log_2$ FC (IX-X vs I-III)
E
OR 2.74
P < 2.2e-16
Bins in a first exon (%)
50
40
30
20
10
0
29%
52%
All (232,964)
Spliced (2,597)
F
Genes (%)
100
50
0
All (13,507)
Spliced (1,523)
G
OR 2.3, P < 2.2e-16
Regionally spliced genes
1,000
500
0
982
281 (96 DE)
1,177
rMATS only
Both
DEXSeq only
Pathway Enrichment: rMATS vs DEXSeq
H
-$Log_{10}$ P, DEXSeq genes
10.0
7.5
5.0
2.5
0.0
0.0
2.5
5.0
7.5
10.0
-$Log_{10}$ P, rMATS genes
Neurexins and neuroligins
Protein protein interactions at synapses
Neuronal system
Glutamatergic synapse
Circadian entrainment
rho = 0.32
overlap OR 204.4, P = 4.3e-24
FDR < 0.05
Neither (5467)
DEXSeq only (106)
rMATS only (4)
Both (16)
I
rMATS
DEXSeq
Protein protein interactions at synapses (Reactome)
Glutamatergic synapse (KEGG)
Dopaminergic synapse (KEGG)
Unblocking of NMDA receptors glutamate binding and activation (Reactome)
Positive regulation of synaptic transmission (BP)
Cardiac conduction (Reactome)
Calcium signaling pathway (KEGG)
Circadian entrainment (KEGG)
Oxytocin signaling pathway (KEGG)
Neurexins and neuroligins (Reactome)
Neuronal system (Reactome)
Long-term potentiation (KEGG)
-$Log_{10}$ FDR
0 1 2 3 4 5 6
Genes
20
40
60

**Figure S6. Regional splicing is largely not accompanied by regional expression changes and is supported by DEXSeq, related to Figure 4**

**(A)** Mean expression ($Log_2$ CPM) against regional $Log_2$ FC (IX-X vs I-III, limma) for WT genes. Colors show genes that are regionally spliced and differentially expressed, spliced only , differentially expressed only, or neither.

**(B)** ΔPSI of each WT regional rMATS event against the $Log_2$ FC of its gene. Spearman $\rho$ of absolute values = 0.02.

**(C)** Percentage of genes regionally differentially expressed among all tested genes (n = 12,056) and among regionally spliced genes (n = 1,276). The odds ratio is from logistic regression of differential expression on splicing, adjusted for expression level and the number of events tested per gene (OR 1.73, $P = 2.4 \times 10^{-12}$).

**(D)** Volcano plot of DEXSeq exon usage between lobules IX-X and I-III in WT mice. Colored bins: FDR < 0.05, $|Log_2 FC| \geq 0.25$ (2,597 bins in 1,523 genes). Positive $Log_2$ FC means higher usage in IX-X. Bins beyond the axis limits are shown as triangles at the edge.

**(E)** Percentage of regional and all tested DEXSeq bins overlapping the first exon of any annotated transcript (52% vs 29%, OR 2.74, Fisher's exact test, $P < 2.2 \times 10^{-16}$.

**(F)** Percentage of genes regionally differentially expressed among all genes tested by DEXSeq (n = 13,507) and among DEXSeq regionally spliced genes (n = 1,523).

**(G)** Genes regionally spliced by rMATS only, by both methods, by DEXSeq only, among the 11,776 genes tested by both. Fisher's exact test for overlap, OR 2.3, $P < 2.2 \times 10^{-16}$.

**(H)** $-Log_{10}$ P for each pathway term from over-representation analysis of rMATS and DEXSeq regionally spliced genes. Colors show terms with FDR < 0.05 in rMATS only, DEXSeq only, both (n = 16) or neither; Spearman $\rho = 0.32$. Fisher's exact test for overlap of significant terms, OR 204.4, $P = 4.3 \times 10^{-24}$.

**(I)** Top 12 pathway terms from each method, with shared terms first. Dot size, number of genes. Color fill, $-Log_{10}$ FDR (Benjamini-Hochberg). The DEXSeq background was expressed genes with at least one tested bin.

See also Table S4.

### Figure S7

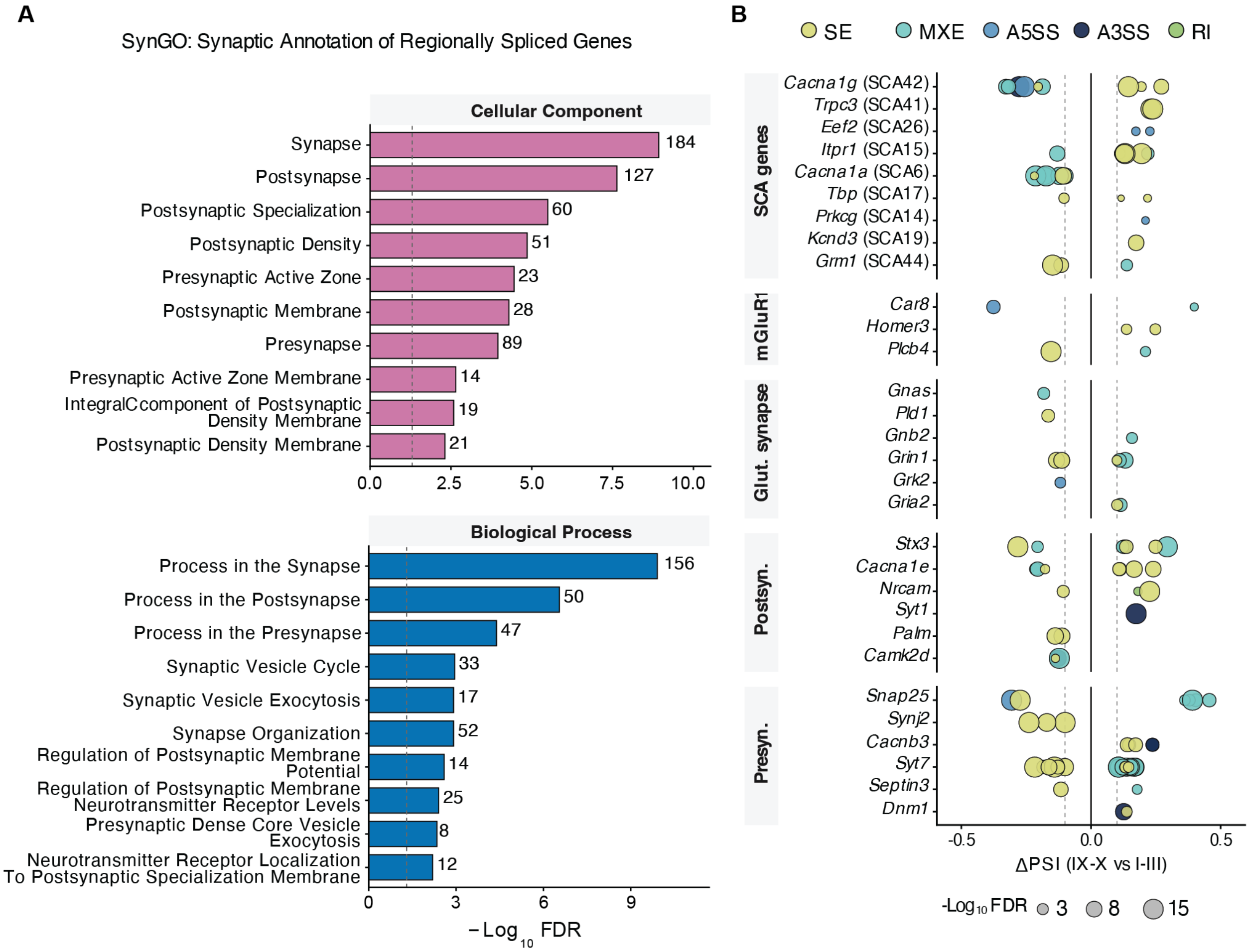



**Figure S7. Splicing of synaptic and ataxia-associated genes, related to Figure 4**

(A) SynGO cellular component (top) and biological process (bottom) terms enriched among WT regionally spliced genes. Bars show $-Log_{10}$ FDR. Labels give the number of genes. Dashed line, FDR = 0.05.

(B) WT regional rMATS events in spinocerebellar ataxia genes (locus in parentheses) and mGluR1 pathway genes. Also shown are genes in the KEGG glutamatergic synapse term from Figure 4D and genes in the postsynaptic and presynaptic SynGO terms from (A). Each gene is shown in one group only. Dots show ΔPSI for each event (IX-X minus I-III). Color, event type. Size, $-Log_{10}$ FDR. Dashed lines, $|\Delta PSI| = 0.1$.

See also Table S4.

### Figure S8

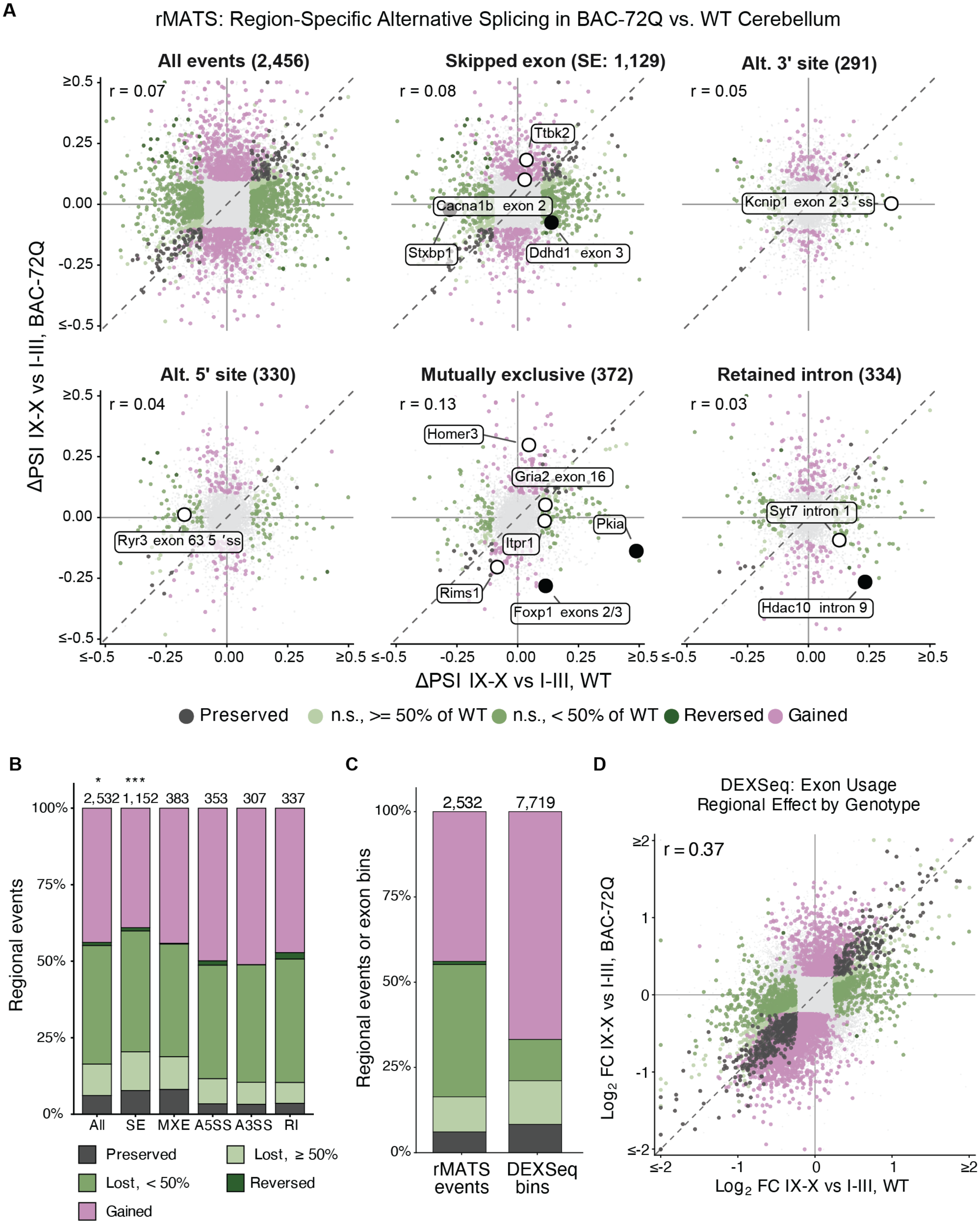

A
rMATS: Region-Specific Alternative Splicing in BAC-72Q vs. WT Cerebellum
ΔPSI IX-X vs I-III, BAC-72Q
ΔPSI IX-X vs I-III, WT
All events (2,456)
r = 0.07
≥0.5
0.25
0.00
-0.25
≤-0.5
Skipped exon (SE: 1,129)
r = 0.08
Ttbk2
Cacna1b exon 2
Stxbp1
Ddhd1 exon 3
Alt. 3' site (291)
r = 0.05
Kcnip1 exon 2 3 ′ss
Alt. 5' site (330)
r = 0.04
Ryr3 exon 63 5 ′ss
≥0.5
0.25
0.00
-0.25
≤-0.5
≤-0.5 -0.25 0.00 0.25 ≥0.5
Mutually exclusive (372)
r = 0.13
Homer3
Gria2 exon 16
Pkia
Itpr1
Rims1
Foxp1 exons 2/3
≤-0.5 -0.25 0.00 0.25 ≥0.5
Retained intron (334)
r = 0.03
Syt7 intron 1
Hdac10 intron 9
≤-0.5 -0.25 0.00 0.25 ≥0.5
Preserved
n.s., >= 50% of WT
n.s., < 50% of WT
Reversed
Gained
B
Regional events
100%
75%
50%
25%
0%
* ***
2,532 1,152 383 353 307 337
All SE MXE A5SS A3SS RI
Preserved
Lost, ≥ 50%
Lost, < 50%
Reversed
Gained
C
Regional events or exon bins
100%
75%
50%
25%
0%
2,532 7,719
rMATS events
DEXSeq bins
D
DEXSeq: Exon Usage
Regional Effect by Genotype
r = 0.37
$Log_2$ FC IX-X vs I-III, BAC-72Q
≥2
1
0
-1
≤-2
≤-2 -1 0 1 ≥2
$Log_2$ FC IX-X vs I-III, WT

**Figure S8. Regional splicing in WT and BAC-72Q mice by event type, related to Figure 5**

**(A)** Regional ΔPSI (IX-X vs I-III) in WT and BAC-72Q mice for rMATS events, all events and by event type. Grey, events testable in both genotypes and regional in neither. Color, status in BAC-72Q: preserved, lost with at least or less than half of the WT ΔPSI remaining, reversed, or gained. Panel titles give the number of regional events. r, Pearson correlation between genotypes. Dashed line, equal ΔPSI. Axes are capped at ±0.5.

(B) Status in BAC-72Q of regional rMATS events, all events and by event type. Numbers above bars give regional events. Stars mark unequal numbers of lost and gained events (binomial test, Benjamini-Hochberg corrected, *FDR < 0.05, ***FDR < 0.001).

(C) Status in BAC-72Q of regional rMATS events and DEXSeq exon bins.

(D) Regional exon usage (DEXSeq, $Log_2$ FC IX-X vs I-III) in WT and BAC-72Q mice, colored as in (A). r, Pearson correlation between genotypes. Axes are capped at ±2.

See also Table S5.

### Figure S9

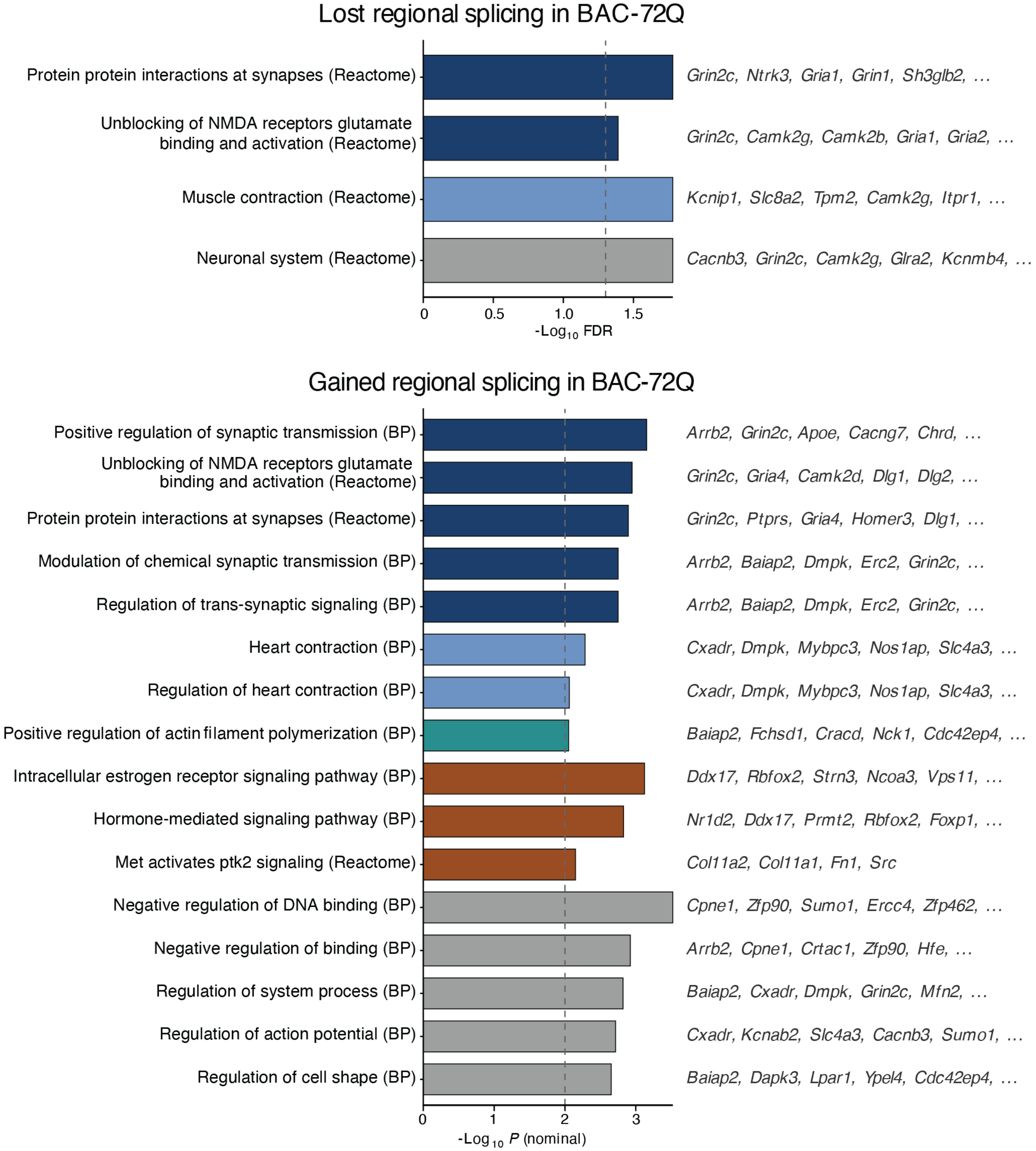

Lost regional splicing in BAC-72Q
Protein protein interactions at synapses (Reactome) *Grin2c, Ntrk3, Gria1, Grin1, Sh3glb2, …*
Unblocking of NMDA receptors glutamate binding and activation (Reactome) *Grin2c, Camk2g, Camk2b, Gria1, Gria2, …*
Muscle contraction (Reactome) *Kcnip1, Slc8a2, Tpm2, Camk2g, Itpr1, …*
Neuronal system (Reactome) *Cacnb3, Grin2c, Camk2g, Glra2, Kcnmb4, …*
0 0.5 1.0 1.5
$-Log_{10}$ FDR
Gained regional splicing in BAC-72Q
Positive regulation of synaptic transmission (BP) *Arrb2, Grin2c, Apoe, Cacng7, Chrd, …*
Unblocking of NMDA receptors glutamate binding and activation (Reactome) *Grin2c, Gria4, Camk2d, Dlg1, Dlg2, …*
Protein protein interactions at synapses (Reactome) *Grin2c, Ptprs, Gria4, Homer3, Dlg1, …*
Modulation of chemical synaptic transmission (BP) *Arrb2, Baiap2, Dmpk, Erc2, Grin2c, …*
Regulation of trans-synaptic signaling (BP) *Arrb2, Baiap2, Dmpk, Erc2, Grin2c, …*
Heart contraction (BP) *Cxadr, Dmpk, Mybpc3, Nos1ap, Slc4a3, …*
Regulation of heart contraction (BP) *Cxadr, Dmpk, Mybpc3, Nos1ap, Slc4a3, …*
Positive regulation of actin filament polymerization (BP) *Baiap2, Fchsd1, Cracd, Nck1, Cdc42ep4, …*
Intracellular estrogen receptor signaling pathway (BP) *Ddx17, Rbfox2, Strn3, Ncoa3, Vps11, …*
Hormone-mediated signaling pathway (BP) *Nr1d2, Ddx17, Prmt2, Rbfox2, Foxp1, …*
Met activates ptk2 signaling (Reactome) *Col11a2, Col11a1, Fn1, Src*
Negative regulation of DNA binding (BP) *Cpne1, Zfp90, Sumo1, Ercc4, Zfp462, …*
Negative regulation of binding (BP) *Arrb2, Cpne1, Crtac1, Zfp90, Hfe, …*
Regulation of system process (BP) *Baiap2, Cxadr, Dmpk, Grin2c, Mfn2, …*
Regulation of action potential (BP) *Cxadr, Kcnab2, Slc4a3, Cacnb3, Sumo1, …*
Regulation of cell shape (BP) *Baiap2, Dapk3, Lpar1, Ypel4, Cdc42ep4, …*
0 1 2 3
$-Log_{10}$ $P$ (nominal)

**Figure S9. Pathway enrichment of genes with lost or gained regional splicing in BAC-72Q.**

GO biological process (BP) and Reactome terms for genes with lost (top) or gained (bottom) regional splicing in BAC-72Q. The top plot shows $-Log_{10}$ FDR, with the dashed line at FDR = 0.05. The bottom plot shows $-Log_{10}$ nominal P, with the dashed line at P = 0.01. Bars are colored by functional category, and example genes for each term are listed at right.


1. McCarthy, M. (2006). Allen Brain Atlas maps 21,000 genes of the mouse brain. Lancet Neurol *5*, 907-908. 10.1016/s1474-4422(06)70594-4.

2. Kozareva, V., Martin, C., Osorno, T., Rudolph, S., Guo, C., Vanderburg, C., Nadaf, N., Regev, A., Regehr, W.G., and Macosko, E. (2021). A transcriptomic atlas of mouse cerebellar cortex comprehensively defines cell types. Nature *598*, 214-219. 10.1038/s41586-021-03220-z.

3. Dansithong, W., Paul, S., Figueroa, K.P., Rinehart, M.D., Wiest, S., Pflieger, L.T., Scoles, D.R., and Pulst, S.M. (2015). Ataxin-2 regulates RGS8 translation in a new BAC-SCA2 transgenic mouse model. PLoS Genet *11*, e1005182. 10.1371/journal.pgen.1005182.

4. Hamel, K., Moncada, E.L., Sheeler, C., Rosa, J.G., Gilliat, S., Zhang, Y., and Cvetanovic, M. (2024). Cerebellar Heterogeneity and Selective vulnerability in Spinocerebellar Ataxia Type 1 (SCA1). Neurobiol Dis *197*, 106530. 10.1016/j.nbd.2024.106530.
